# Engineering Extracellular Vesicles for the Delivery of Cis- and Trans-Amplifying RNA Replicons

**DOI:** 10.64898/2026.12.22.776188

**Authors:** Xiang Ma, Constance L. Cepko

## Abstract

Self-amplifying RNA (saRNA) provides a promising platform for vaccines and protein replacement therapy. Its ability to amplify within recipient cells enables higher and more sustained protein expression at lower RNA doses than conventional mRNA. However, the large size of saRNA complicates RNA manufacturing and lipid nanoparticle (LNP) formulation, while delivery using virus-like replicon particles (VRPs) raises biosafety concerns. Here, we adapted our previously developed engineered extracellular vesicle (EV) platform to deliver saRNA derived from Sindbis virus. RNA replicons are produced and packaged directly in producer cells without the need for *in vitro* RNA synthesis or LNP formulation. This approach also eliminates the need for helper RNAs sharing long homologous sequences with saRNA, thereby reducing the recombination risks associated with VRPs. We first established a DNA-based production system for cis-amplifying RNA replicons. Unexpectedly, efficient initiation of RNA amplification from DNA templates in producer cells was associated with lower EV yields. We hypothesized that early RNA amplification triggers host shutoff, thereby reducing the expression of proteins required for EV production. We further developed a DNA-based trans-amplifying RNA system in which the replicase is encoded by conventional mRNA, separate from the RNA replicon encoding the protein of interest. Following EV-mediated delivery, both cis- and trans-amplifying RNA enhanced protein expression compared with conventional mRNA, with cis-amplifying RNA achieving higher protein expression and trans-amplifying RNA better preserving cell viability. Together, these findings establish engineered EVs as an alternative platform for the production and delivery of saRNA, bypassing several limitations of existing delivery approaches.

**Significance Statement:** Self-amplifying RNA offers the potential for enhanced protein expression, but existing delivery approaches face manufacturing and biosafety challenges. We developed an engineered extracellular vesicle platform capable of delivering both cis- and trans-amplifying RNA without requiring *in vitro* RNA transcription and reducing recombination risk. We found that efficient replicon initiation in producer cells compromised functional EV production, highlighting the importance of coordinating RNA amplification with the expression of EV-packaging and fusogenic proteins. Both cis- and trans-amplifying RNA systems substantially enhanced protein expression compared with conventional mRNA. Cis-amplifying RNA achieved higher expression but reduced recipient cell viability, whereas trans-amplifying RNA better preserved cell viability. These findings establish an alternative approach for saRNA delivery with potential applications in vaccine and other RNA therapeutics.

## Introduction

Self-amplifying RNAs (saRNAs) derived from positive-strand RNA viruses, particularly alphaviruses, have emerged as a promising platform for RNA delivery. They have found applications for vaccines against infectious diseases and cancer, as well as for protein replacement therapy. Unlike conventional mRNA, saRNA encodes a viral RNA replicase that amplifies RNA within recipient cells, enabling increased and prolonged protein expression at lower RNA doses (Bloom et al 2021, Casmil et al 2025, Ljungberg & Liljestrom 2015, Lundstrom 2021, Mc Cafferty et al 2021, McGee et al 2025, Vallet & Vignuzzi 2025, Vogel et al 2018, Wayne & Blakney 2024, Zhang et al 2026, Zong et al 2026). In alphavirus-derived saRNA systems, the nonstructural proteins, nsP1-4, form an RNA replicase that synthesizes genomic and subgenomic RNAs, with the latter directing expression of the gene of interest (GOI) (Boghici et al 2026, Rupp et al 2015, Strauss & Strauss 1994). Efficient intracellular delivery of saRNA is essential for initiating RNA amplification and subsequent protein expression. Lipid nanoparticles (LNPs) have been widely used for saRNA delivery, typically by encapsulating *in vitro* transcribed (IVT) saRNA (Geall et al 2012, McGee et al 2025, Oda et al 2024, Zhang et al 2026). However, alphavirus-derived saRNA is substantially larger than conventional mRNA because it contains the coding sequence for the large viral replicase (approximately 7 kb). This presents a challenge for IVT production, purification, and LNP formulation. In particular, the long saRNA transcripts are more susceptible to fragmentation during LNP formulation, potentially compromising RNA integrity and delivery of functional RNA (Casmil et al 2025, Ly et al 2022, Popova et al 2024).

As an alternative to LNP-mediated delivery, saRNA can be delivered using virus-like replicon particles (VRPs). They are typically produced by introducing IVT saRNA and helper RNAs encoding the structural proteins into permissive producer cells. The nonstructural proteins, nsP1-4, encoded by the saRNA, mediate its amplification in cis and the replication of helper RNAs in trans. The viral structural proteins then package the saRNA genome into VRPs and mediate its entry into recipient cells. VRP systems have been developed from several alphaviruses, including Sindbis virus, Semliki Forest virus, and Venezuelan equine encephalitis virus, and have demonstrated functional RNA delivery and induction of immune responses in preclinical studies (Bredenbeek et al 1993, Dominguez et al 2023, Frolov et al 1996, Hubby et al 2007, Liljestrom & Garoff 1991, Perri et al 2003, Polo et al 1999, Pushko et al 1997, Reed et al 2014). However, a major concern associated with VRP production is the potential generation of replication-competent viruses through RNA recombination. To reduce this risk, the structural protein genes are often separated into two helper RNAs. Nevertheless, the potential for recombination remains, raising biosafety concerns as some alphaviruses can cause severe human disease (Frolov et al 1997, Hajjou et al 1996, Hick et al 2024a, Hick et al 2024b, Hill et al 1997, Hyvarinen et al 2013, Kamrud et al 2010, Raju et al 1995, Smerdou & Liljestrom 1999, Weiss & Schlesinger 1991).

An alternative RNA design that may address some of the limitations associated with both LNP- and VRP-mediated delivery is the trans-amplifying RNA system, in which the RNA encoding the GOI is separated from the RNA encoding the replicase. This approach reduces the size of the individual RNA molecules and lowers the risk of generating replication-competent viruses through recombination (Beissert et al 2020, Blakney et al 2018, Perkovic et al 2023, Schmidt et al 2022, Spuul et al 2011, Yildiz et al 2024a, Zimmermann & Erbar 2024). Beyond these potential advantages, the replicase (nsP1-4) can be supplied as conventional nonreplicating mRNA, such that only the RNA encoding the GOI needs to be in the form of a replicon. This configuration uncouples replicase expression from RNA amplification, potentially reducing replication-associated cytotoxicity (Beissert et al 2020, Perkovic et al 2023). However, efficient trans-amplification requires the co-delivery of replicase-encoding mRNA and replicon RNA into the same recipient cell, posing an additional challenge for LNP formulation and delivery (Yildiz et al 2024b).

Engineered extracellular vesicles (EVs) provide an alternative for delivering saRNA without requiring native alphavirus structural proteins, thereby avoiding the recombination risks associated with VRP helper RNAs. The RNA-packaging and cell-entry functions of alphavirus structural proteins can instead be provided by engineered EV-packaging and fusogenic proteins, respectively. In a previous study, we developed an optimized modular EV platform for functional mRNA delivery. This platform integrates membrane-targeting, multimeric scaffolding, RNA-binding, and ESCRT-recruitment domains to facilitate RNA packaging and EV release in producer cells, and employs the vesicular stomatitis virus glycoprotein (VSV-G) to mediate EV entry into recipient cells (Ma et al 2026). It provides a potential strategy for delivering alphavirus-derived cis- and trans-amplifying RNA. However, extending EV-mediated delivery to saRNA presents several challenges. In particular, as alphavirus is known to inhibit the transcription and translation of host cell proteins, replicon amplification in producer cells may inhibit the expression of EV-packaging and fusogenic proteins, thereby compromising EV production (Akhrymuk et al 2018, Akhrymuk et al 2012, Garmashova et al 2007). In addition, subgenomic RNAs accumulate at substantially higher levels than genomic RNA during Sindbis virus replication (Grakoui et al 1989, Kuhn et al 1996, Sokoloski et al 2017). These shorter RNAs, encoding only the GOI, may compete with full-length genomic RNA encoding both the replicase and the GOI for EV packaging. However, only genomic RNA can initiate self-amplification following delivery.

Here, we investigated the application of the modular EV platform to the delivery of Sindbis virus-derived cis- and trans-amplifying RNA replicons. We first evaluated DNA-launched cis-amplifying replicons with different terminal ribozyme configurations to examine the relationship between replicon initiation efficiency and EV production. We then investigated a Sindbis capsid-derived RNA-binding peptide as an alternative RNA-binding motif and examined how the dose and timing of primary EV delivery influence secondary EV production. We also evaluated different nsP2 variants to identify mutations that reduce replicon-associated inhibition of cellular gene expression and improve EV yields. Finally, we developed an EV-based trans-amplifying RNA system and compared GOI expression and recipient cell viability following delivery of conventional mRNA, cis-amplifying RNA, and trans-amplifying RNA. Together, this study establishes a framework for EV-mediated delivery of saRNA and highlights the importance of balancing replicon amplification with helper-protein expression, particularly their relative timing, to achieve efficient EV production and RNA replicon delivery.

## Results

### λ**N-Mediated Packaging of Cis-Amplifying mRNA into Extracellular Vesicles (EVs)**

We first investigated whether the λN-based RNA packaging system described in our previous study (Ma et al 2026) could be adapted for the EV-mediated delivery of Sindbis virus-derived cis-amplifying mRNA. The Sindbis virus-derived replicon vector was based on pSinRep5, which was originally developed from the Toto1101 infectious cDNA clone (Bredenbeek et al 1993, Chen et al 2019, Kebschull et al 2016a). Whereas conventional Sindbis VRP production relies on *in vitro* transcribed RNA (Bredenbeek et al 1993, Chen et al 2019, Kebschull et al 2016a, Kebschull et al 2016b), we adopted a layered DNA-launched replicon system to simplify EV production by eliminating the need for *in vitro* RNA transcription (Dubensky et al 1996, Herweijer et al 1995, Yamanaka & Xanthopoulos 2004).

Following the nomenclature established in our previous study, plasmids encoding RNA cargoes and EV-packaging proteins are designated EVC and EVP, respectively (Ma et al 2026). In the replicon plasmid, i.e., the EVC plasmid encoding both the replicase and the GOI, the CAG promoter drives RNA polymerase II-mediated transcription of a primary transcript. This transcript has the CAG-associated hybrid intron, followed by the 5′ UTR, the complete replicon sequence, the 3′ UTR, and a poly(A) sequence. After splicing of the hybrid intron, the exported mature RNA is expected to contain the full replicon sequence flanked by the 5′ and 3′ UTRs and a poly(A) tail. Because additional nonviral nucleotides at the 5′ and 3′ ends of Sindbis virus RNA may impair efficient RNA replication (Dubensky et al 1996, Rice et al 1987), we placed a hammerhead ribozyme immediately upstream of the replicon 5′ end and a hepatitis delta virus (HDV) antigenomic ribozyme immediately downstream of the replicon 3′ end. These ribozymes can remove nonviral flanking sequences and generate authentic replicon termini (EVC-SIN-EGFP 1). This design is analogous to ribozyme-based strategies used in rabies virus reverse-genetics systems to generate authentic viral RNA termini (Ghanem et al 2012). Cleavage by the 5′ hammerhead ribozyme removes the cap-bearing upstream sequence, generating an uncapped replicon RNA with a 5′-hydroxyl terminus (Fedor & Uhlenbeck 1992). Notably, Sindbis virus naturally produces substantial amounts of uncapped genomic RNA during replication (Karki et al 2025, Sokoloski et al 2015), suggesting that uncapped RNA species may participate in the viral replication cycle. To determine the contribution of each ribozyme to Sindbis replicon activity, we generated three additional constructs: EVC-SIN-EGFP 2, containing only the 3′ HDV ribozyme; EVC-SIN-EGFP 3, containing only the 5′ hammerhead ribozyme; and EVC-SIN-EGFP 4, containing neither ribozyme (Fig. 1 *A* and *B*).

**Fig. 1.**
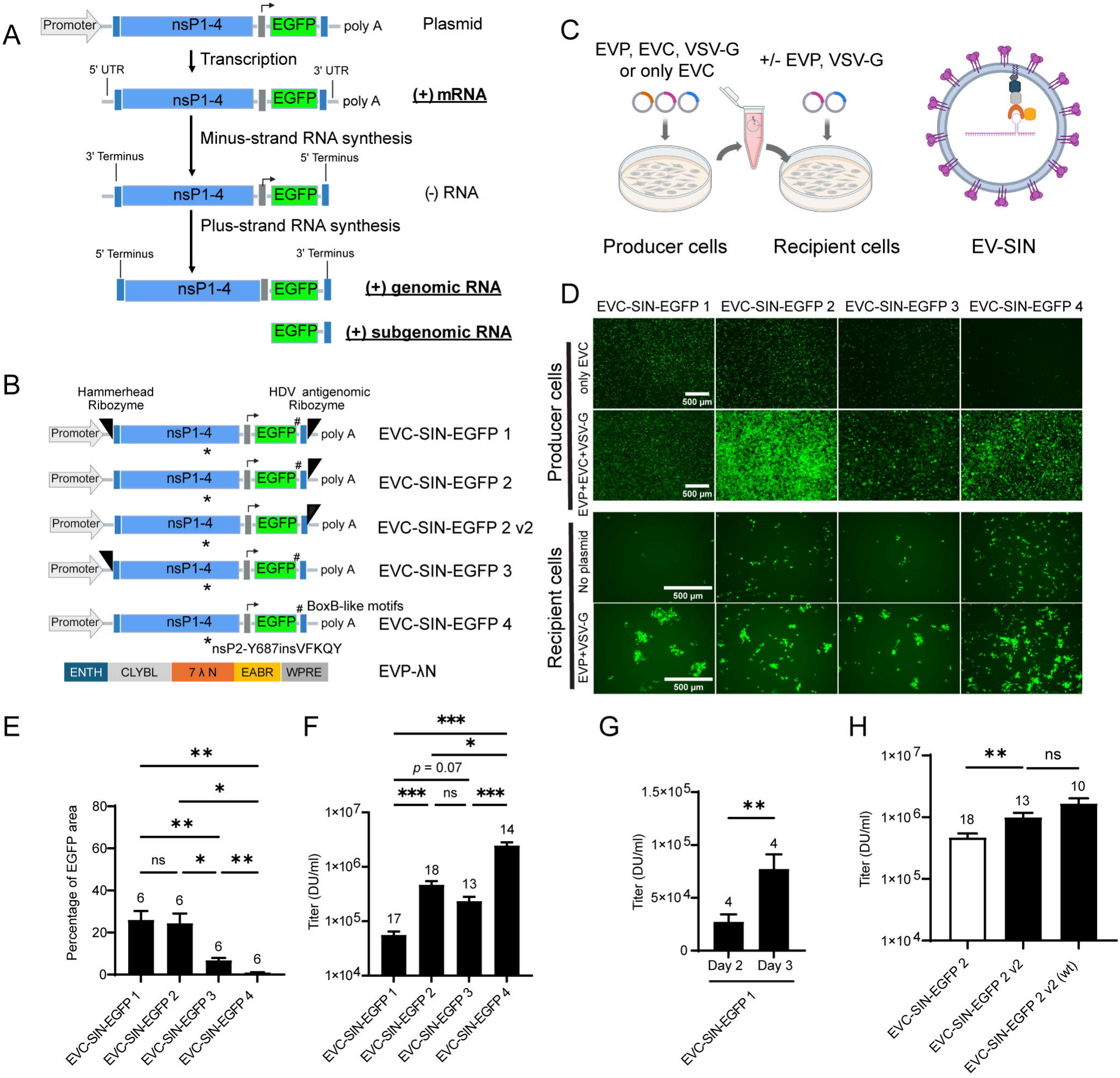
Design and evaluation of DNA-launched cis-amplifying replicons for λN-mediated packaging into EVs. (A) Schematic of DNA-launched cis-amplifying replicons. The three positive-strand RNA species shown in bold can potentially be packaged into EVs. (B) Schematic representation of five EVC-SIN-EGFP constructs containing different combinations of the 5′ hammerhead and 3′ HDV antigenomic ribozymes, together with the EVP-λN packaging construct. EVC and EVP designate plasmids encoding RNA cargoes and EV-packaging proteins, respectively. The position of the five-amino-acid insertion in nsP2 is indicated by an asterisk (*), and the three putative BoxB-like motifs within the untranslated region shared by genomic and subgenomic RNAs are indicated by hash symbol (#). (C) Experimental schematic of EV production, titration, and secondary EV production in recipient cells with or without transfection of EVP and VSV-G helper plasmids, along with a schematic illustration of EVs. (D) Representative fluorescent images of producer cells following plasmid transfection and recipient cells for titration or secondary EV production. (E) Quantification of the percentage of EGFP-positive area in producer cell cultures following direct transfection with the four EVC constructs alone. (F) EV titers in supernatants collected from producer cells transfected with each of the four EVC constructs together with EVP-λN and VSV-G. (G) EV titers in supernatants collected at 2 or 3 days after transfection of producer cells with EVC-SIN-EGFP 1, EVP-λN, and VSV-G. (H) EV titers in supernatants collected from producer cells transfected with each of the three EVC constructs together with EVP-λN and VSV-G.

Following transcription from the DNA template, uncleaved replicon RNA transcripts retain their 5′ cap, allowing translation of the Sindbis virus nonstructural polyprotein, P1234, via readthrough at the opal stop codon. Subsequent proteolytic cleavage generates the early replication complex, comprising P123 and nsP4, which initiates negative-strand RNA synthesis. Further processing of P123 into individual nonstructural proteins promotes positive-strand genomic and subgenomic RNA synthesis (Boghici et al 2026, Rupp et al 2015, Strauss & Strauss 1994). The newly synthesized positive-strand genomic RNA serves as both a template for further RNA replication and an mRNA encoding the viral replicase, whereas subgenomic RNA, synthesized from an internal promoter, directs expression of the GOI (EGFP in this case). All positive-strand RNAs may be accessible for EV packaging, although only full-length genomic replicon RNA is expected to initiate self-amplification following delivery to recipient cells. In contrast, negative-strand RNA remains predominantly associated with membrane-bound replication compartments known as spherules and is therefore less likely to be available for EV packaging (Frolova et al 2010, Pietila et al 2018) (Fig. 1*A*).

Sindbis virus replication induces rapid cytopathic effects through inhibition of host transcription and translation (Akhrymuk et al 2018, Akhrymuk et al 2012, Garmashova et al 2007). Because efficient EV production requires sustained expression of plasmid-encoded EV packaging components and VSV-G, replicon-induced host shutoff could compromise EV production. Previous studies have identified several mutations in Sindbis virus nonstructural protein 2 (nsP2) that permit persistent, noncytopathic RNA replication (Agapov et al 1998, Akhrymuk et al 2018, Dryga et al 1997, Frolov et al 1999, Frolov et al 2009, Perri et al 2000). To minimize replicon-induced cytotoxicity while maintaining RNA replication, we initially generated a Sindbis replicon variant carrying a five-amino-acid insertion (VFKQY) immediately after residue Y687 of nsP2. This insertion was previously shown to markedly reduce nsP2-mediated host transcriptional shutoff and cytotoxicity while preserving productive viral replication, although at a lower level than that of wild-type Sindbis virus (Frolov et al 2009) (Fig. 1*B*).

To evaluate the functional delivery of Sindbis virus-derived cis-amplifying RNA, baby hamster kidney (BHK-21) producer cells were cotransfected with the λN-based RNA packaging construct (EVP-λN, previously designated EVP-15) (Ma et al 2026), VSV-G, and one of four EVC-SIN-EGFP variants. At 3 d post-transfection, culture supernatants were harvested, and EV titers were quantified using BHK-21 recipient cells. Detection was via an assay similar to that described previously, which used a Cre-reporter to detect EV-packaged RNA for Cre recombinase (Ma et al 2026). However, in this case, EGFP-positive cells were counted directly without need for such a reporter, as expression from saRNA is so much higher than that of conventional mRNA, as was used in our previous study (Fig. 1*C*). Unexpectedly, EVC-SIN-EGFP 4, which retained both the 5’ and 3’ nonviral flanking sequences, generated the highest EV titer among the four constructs (Fig. 1 *D* and *F*). In parallel, to determine if the delivered replicon RNA could support secondary EV production, we transfected recipient BHK-21 cells with EVP-λN and VSV-G plasmids at the time of EV addition. EGFP-positive colonies were observed using EV supernatants derived from all four constructs, with EVC-SIN-EGFP 4 producing the greatest number of colonies (Fig. 1*D*). These findings suggest that EV-delivered replicon RNA can support secondary EV production.

We next compared replicon activity following transfection of the four EVC-SIN-EGFP plasmids alone into BHK-21 cells. In contrast to the EV titration results, EVC-SIN-EGFP 4 produced the smallest EGFP-positive area, whereas EVC-SIN-EGFP 1, containing both ribozymes, produced the largest (Fig. 1 *D* and *E*). These results suggest that removal of nonviral flanking sequences facilitates the initiation of Sindbis replicon RNA self-amplification following DNA transfection. We also observed a marked increase in the EGFP-positive area in producer cells cotransfected with EVC-SIN-EGFP 4, EVP, and VSV-G compared with cells transfected with EVC-SIN-EGFP 4 alone (Fig. 1*D*). This finding suggests that EVs released from the small fraction of cells initially undergoing replicon amplification may deliver functional replicon RNA to neighboring cells, allowing its spread throughout the culture. To determine whether the low EV titer of EVC-SIN-EGFP 1 resulted from prolonged culture, we also harvested supernatants at 2 d rather than 3 days post-transfection, as was done for the first round of experiments. The EV titer was lower than that harvested at 3 d (Fig. 1*G*), indicating that the lower titer of EVC-SIN-EGFP 1 was not simply attributable to a decline during the additional day of culture following EV release. Together, these results revealed an inverse relationship between the efficiency of initiation of replicon self-amplification in producer cells following plasmid transfection and the EV titers produced across the four replicon constructs.

Our previous study explored the use of the phage-derived RNA binding peptide λN and its cognate BoxB sequence for RNA packaging into EVs. We found that efficient RNA delivery by the λN-based EV packaging system did not require a canonical BoxB sequence in the cargo RNA, as λN could recognize noncanonical BoxB-like sequences (Ma et al 2026). Sequence analysis of the Sindbis replicon identified multiple putative BoxB-like motifs, three of which were located within the untranslated region shared by genomic and subgenomic RNAs. Because the shorter subgenomic RNA could potentially compete with full-length genomic RNA for EV packaging, we hypothesized that removing these motifs might favor the packaging of full-length genomic RNA. To test this hypothesis, we generated EVC-SIN-EGFP 2 v2, in which all these three putative motifs were deleted (Fig. 1*B*). This modification increased EV titers relative to the parental EVC-SIN-EGFP 2 construct (Fig. 1*H*).

Finally, to assess the contribution of the nsP2 Y687-VFKQY insertion, we generated a corresponding replicon containing wild-type nsP2 based on EVC-SIN-EGFP 2 v2. No significant difference in EV titer was observed between the two variants (Fig. 1*H*), suggesting that attenuation of nsP2-mediated host transcriptional shutoff does not substantially enhance functional EV production under the conditions tested.

### Test of Sindbis Virus Capsid RNA-Binding Peptide

Previous studies identified a 32-amino-acid region (residues 81-112) of the Sindbis virus capsid protein that recognizes the genomic RNA encapsidation signal and contributes to the initiation of nucleocapsid assembly (Linger et al 2004, Warrier et al 2008). To investigate whether this RNA-binding peptide could replace λN in the engineered EV packaging system, we generated four EVP variants in which the seven copies of λN in EVP-λN were replaced with one, two, or three copies of the capsid-derived peptide CP(81-112), or the full-length capsid protein (Fig. 2*A*). These constructs were co-expressed with EVC-SIN-EGFP 2 v2 containing wild-type nsP2 and VSV-G. Among the four variants, the EVP construct containing a single copy of CP(81-112) generated the highest EV titer (Fig. 2*B*). Unlike increasing the number of λN copies (Ma et al 2026), increasing the number of CP(81-112) copies did not improve EV production. We speculate that, unlike the monomeric RNA-binding peptide λN, CP(81-112) can form RNA-associated dimers that may increase steric interference between EVP and bound RNA (Legault et al 1998, Linger et al 2004, Tan & Frankel 1995), thereby limiting the benefits of increasing the number of RNA-binding motif copies. No functional EVs were detected in the absence of VSV-G, whereas omission of the EVP packaging construct reduced the EV titer to approximately 6% of that obtained with EVP-CP(81-112). This residual activity is consistent with previous reports demonstrating that VSV-G alone can support the spread of alphavirus replicon RNA independently of capsid-mediated packaging (Diatta et al 2005, Rolls et al 1996, Rolls et al 1994, Rose et al 2014) (Fig. 2*C*).

**Fig. 2.**
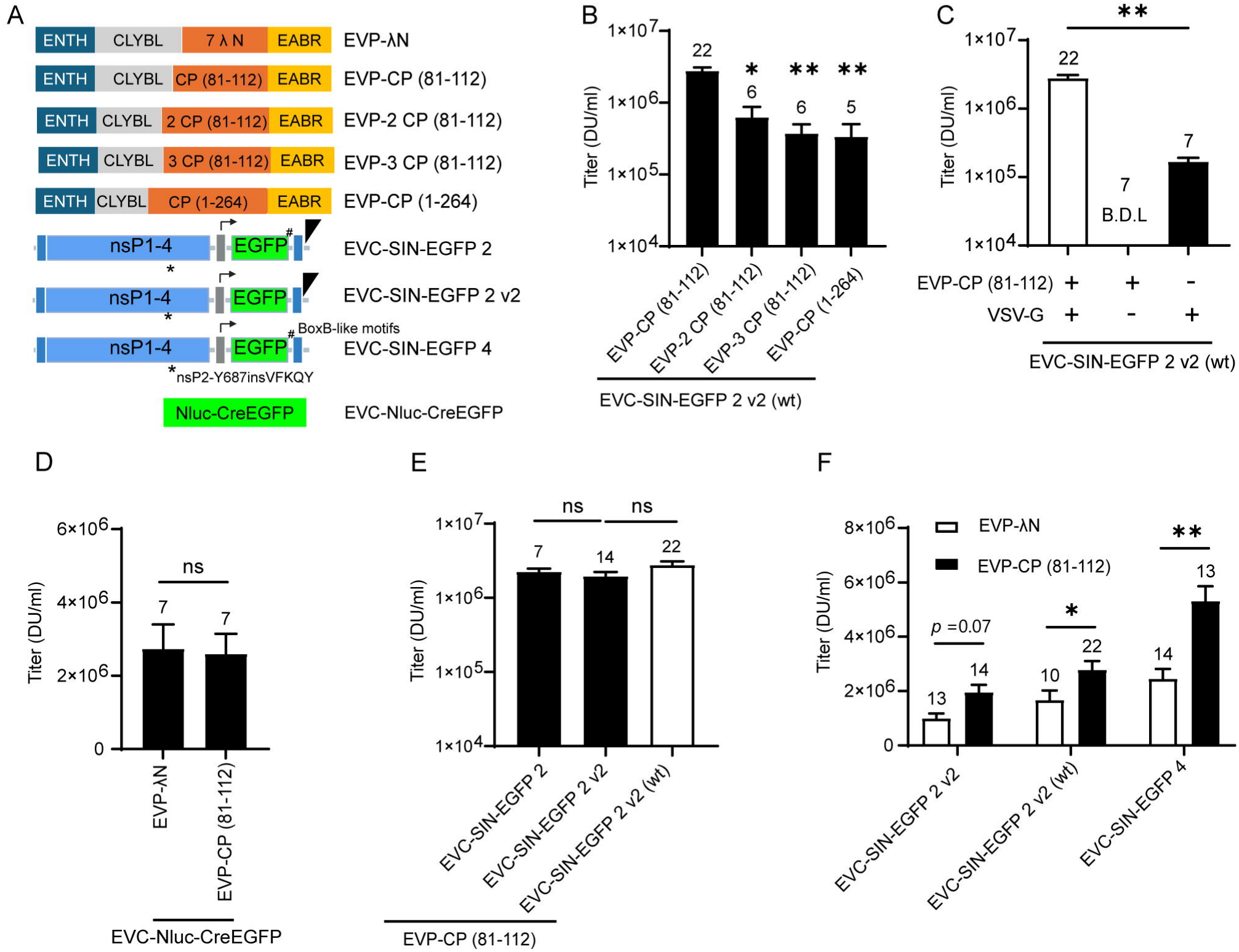
Evaluation of Sindbis capsid-derived RNA-binding peptide for EV packaging. (A) Design of EVP variants containing one, two, or three copies of CP(81-112) or full-length Sindbis virus capsid protein, together with four EVC constructs. (B) EV titers generated using different EVP variants, VSV-G, and EVC-SIN-EGFP 2 v2 (wt), a variant lacking the three BoxB-like motifs and carrying wild-type nsP2. (C) EV titers generated with EVC-SIN-EGFP 2 v2 (wt) in the presence or absence of EVP-CP(81-112) and VSV-G. (D) EV titers generated using conventional Nluc-CreEGFP mRNA with EVP-λN or EVP-CP(81-112). (E) EV titers generated using different EVC constructs combined with EVP-CP(81-112). (F) Comparison of EV titers generated using EVP-λN or EVP-CP(81-112) with three EVC constructs.

Having established CP(81-112) as an alternative RNA-binding peptide for Sindbis replicon delivery, we next asked whether its packaging activity was dependent on the genomic RNA encapsidation signal. To address this question, we compared EVP-λN and EVP-CP(81-112) using a conventional mRNA cargo encoding Nluc-CreEGFP (previously designated EVC-6) (Ma et al 2026). Both packaging constructs generated comparable EV titers (Fig. 2*D*), indicating that neither peptide strictly requires its canonical RNA recognition sequence for functional EV production. We next examined whether the BoxB-mimic motifs within the Sindbis replicon differentially affected λN- and CP(81-112)-mediated EV production. In contrast to λN-mediated packaging, CP(81-112)-mediated packaging yielded comparable EV titers with EVC-SIN-EGFP 2 and EVC-SIN-EGFP 2 v2, which differ in the presence of three BoxB-mimic motifs within the untranslated region shared by genomic and subgenomic RNAs (Fig. 2*E*). These findings suggest that the BoxB-mimic motifs influence EV production mediated by λN but not CP(81-112), consistent with their distinct RNA recognition specificities. The ability of CP(81-112) to support functional EV production independently of its canonical recognition motif may reflect its nonspecific RNA-binding activity. CP(81-112) is a highly basic peptide that exhibits nonspecific RNA binding, although with approximately 10-fold lower affinity than its binding to the Sindbis encapsidation signal (Linger et al 2004). Thus, electrostatic interactions between CP(81-112) and the negatively charged RNA backbone may contribute to its packaging activity.

Consistent with the results obtained using EVP-λN (Fig. 1*H*), no significant difference in EV titer was observed between replicons containing the nsP2 Y687-VFKQY insertion and wild-type nsP2 (Fig. 2*E*). This finding suggests that attenuation of nsP2-mediated host transcriptional shutoff does not substantially affect CP(81-112)-mediated functional EV production under the conditions tested. To further compare the effects of RNA-binding motifs on functional EV production, we performed a two-way ANOVA using three EVC-SIN-EGFP constructs combined with either EVP-λN or EVP-CP(81-112). The analysis revealed significant effects of both replicon identity and EV-packaging construct identity, as well as a significant interaction between them, indicating that the magnitude of the difference in EV titers between EVP-λN and EVP-CP(81-112) varied among the replicon constructs. Post hoc multiple comparisons revealed that EVP-CP(81-112) produced significantly higher EV titers than EVP-λN when combined with EVC-SIN-EGFP 4 or EVC-SIN-EGFP 2 v2 (wt). The difference approached, but did not reach statistical significance, with EVC-SIN-EGFP 2 v2 (*p* = 0.07) (Fig. 2*F*). Together, these results demonstrate that EVP-CP(81-112) improves EV titers compared with EVP-λN across multiple Sindbis replicon constructs.

Sequence-independent RNA interactions could also facilitate the incorporation of other transcripts expressed in producer cells, including EVP-CP(81-112) and VSV-G mRNAs. Consistent with the possibility of additional RNA packaging, in recipient cells, we occasionally observed small clusters of EGFP-positive cells following addition of diluted EVs (SI Appendix, Fig. *S1*). However, further passage of culture supernatants from these recipient cells did not result in colony formation, indicating that replication-competent infectious particles did not arise from RNA recombination among the Sindbis replicon, EVP-CP(81-112), and VSV-G mRNA under the conditions tested. Transient EV production in recipient cells resulting from copackaging and delivery of sufficient amounts of EVP-CP(81-112) and VSV-G mRNAs, together with Sindbis replicon RNA, could explain the occasional formation of EGFP-positive cell clusters.

Having established that EV-delivered replicon RNA could support secondary EV production, we used this system to investigate the observed inverse relationship between the efficiency of replicon initiation following plasmid transfection and EV titers (Fig. 1). To mimic the relatively low and high efficiencies of replicon initiation observed with EVC-SIN-EGFP 4 and EVC-SIN-EGFP 1, respectively, we delivered primary EVs at low and high multiplicities of infection (MOIs) into BHK-21 cells. These cells were also transfected with EVP-CP(81-112) and VSV-G expression plasmids to support secondary EV production (Fig. 3A). Using primary EVs generated by cotransfection of EVC-SIN-EGFP 4, EVP-CP(81-112), and VSV-G plasmids, we found that high-MOI delivery simultaneous with EVP and VSV-G plasmid transfection resulted in low secondary EV titers. In contrast, low-MOI delivery increased secondary EV titers by approximately 13-fold (Fig. 3*C*). However, delaying high-MOI EV delivery until 1 d after EVP and VSV-G plasmid transfection restored EV titers. Fluorescence imaging further revealed that the number of EGFP-positive cells increased after day 1 in the low-MOI group but not in the high-MOI group (Fig. 3*B*). Similarly, primary EVs generated from EVC-SIN-EGFP 2 v2 containing wild-type nsP2 produced high secondary EV titers when delivered at low MOI, indicating that efficient secondary EV production is not restricted to the EVC-SIN-EGFP 4 replicon construct (Fig. 3*D*). Together, these findings demonstrate that limiting the proportion of producer cells initially receiving primary EV-delivered replicon RNA, or allowing EVP and VSV-G proteins to accumulate before replicon delivery, can improve secondary EV production.

**Fig. 3.**
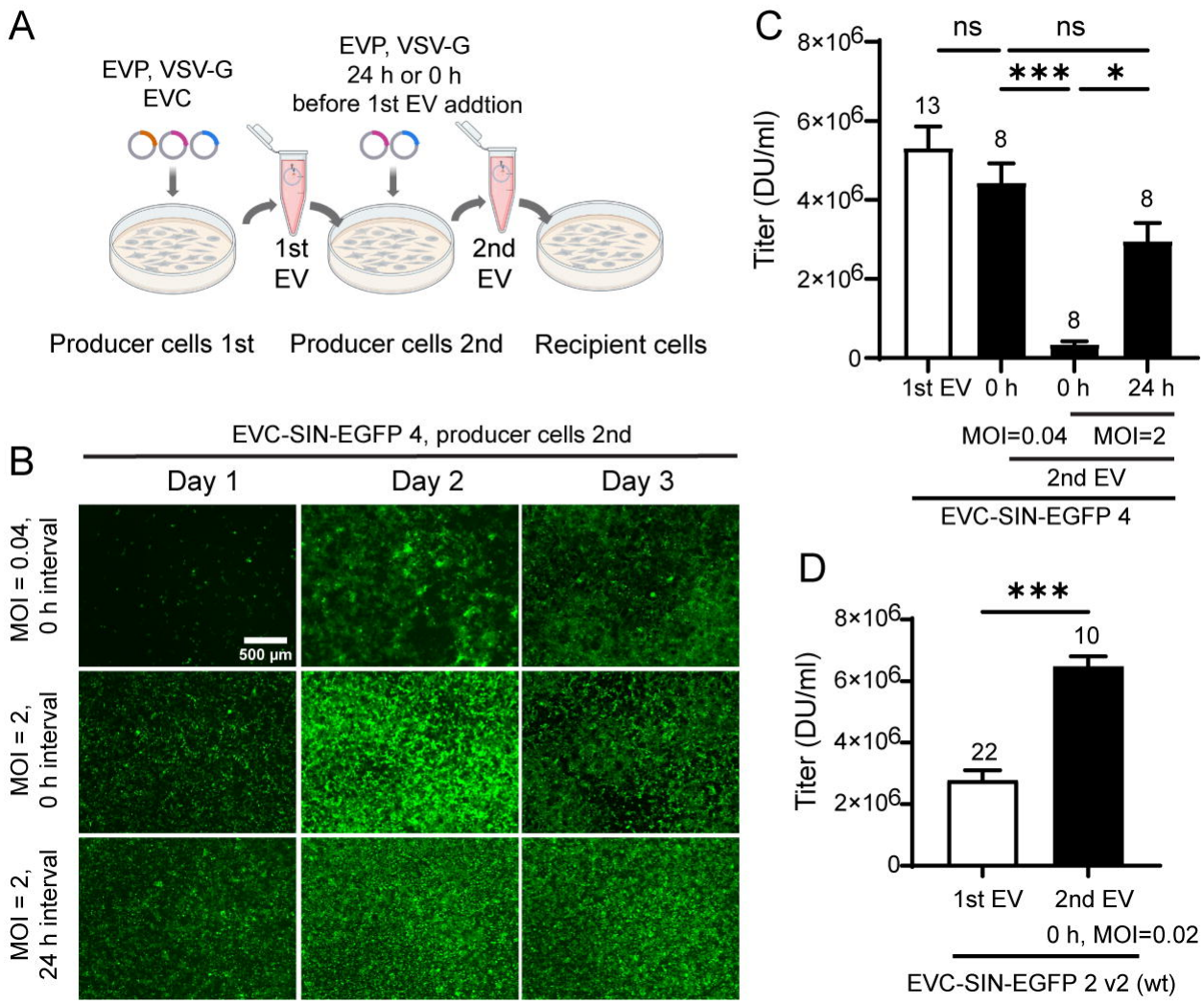
Influence of primary EV dose and delivery timing on secondary EV production. (A) Experimental schematic of secondary EV production following delivery of primary EVs generated using EVC-SIN-EGFP variants, EVP-CP(81-112), and VSV-G to recipient cells transfected with EVP-CP(81-112) and VSV-G expression plasmids, with varying MOIs and timing of primary EV delivery. (B) Representative fluorescence images of recipient cells over time following primary EV delivery at low or high MOIs and at different time points relative to helper plasmid transfection. (C) EV titers of primary and secondary EVs generated following primary EV delivery at different MOIs, either simultaneously with helper-plasmid transfection or 24 hours later. (D) EV titers of primary and secondary EVs generated using primary EVs derived from EVC-SIN-EGFP 2 v2 (wt) at low MOI simultaneously with helper-plasmid transfection.

To further optimize functional EV production, we evaluated additional nsP2 mutations previously associated with reduced cytotoxicity and persistent RNA replication (Agapov et al 1998, Akhrymuk et al 2018, Dryga et al 1997, Frolov et al 1999). We introduced four nsP2 mutations individually (P683Q, P726G, P726L, and P726S) into the Sindbis replicon backbone lacking both the 5′ hammerhead and 3′ HDV antigenomic ribozymes, generating EVC-SIN-EGFP 5, 6, 7, and 8, respectively. A corresponding construct containing wild-type nsP2 (EVC-SIN-EGFP 4 (wt)) was generated for comparison (Fig. 4*A*). Among the tested variants, only the P683Q mutant, previously shown to be defective in host transcriptional inhibition (Akhrymuk et al 2018), generated EV titers comparable to those obtained with EVC-SIN-EGFP 4, which carries the Y687-VFKQY insertion (Fig. 4*B*). In contrast, the other three mutants produced only sparse EGFP-positive cells in producer cell cultures (Fig. 4*A*), suggesting impaired replicon self-amplification initiation and/or EV production. No significant difference in EV titer was observed among EVC-SIN-EGFP 4, EVC-SIN-EGFP 5, and the corresponding construct containing wild-type nsP2 (Fig. 4*B*). Together with the results shown in Figs. 1*H* and 2*E*, these findings suggest that attenuation of nsP2-mediated host transcriptional shutoff does not necessarily enhance functional EV production. Moreover, consistent with Fig. 2*C*, no functional EVs were detected in the absence of VSV-G, whereas omission of the EV-packaging construct reduced the titer of EVC-SIN-EGFP 5-derived EVs to approximately 4% of that obtained with EVP-CP(81-112) (Fig. 4*B*).

**Fig. 4.**
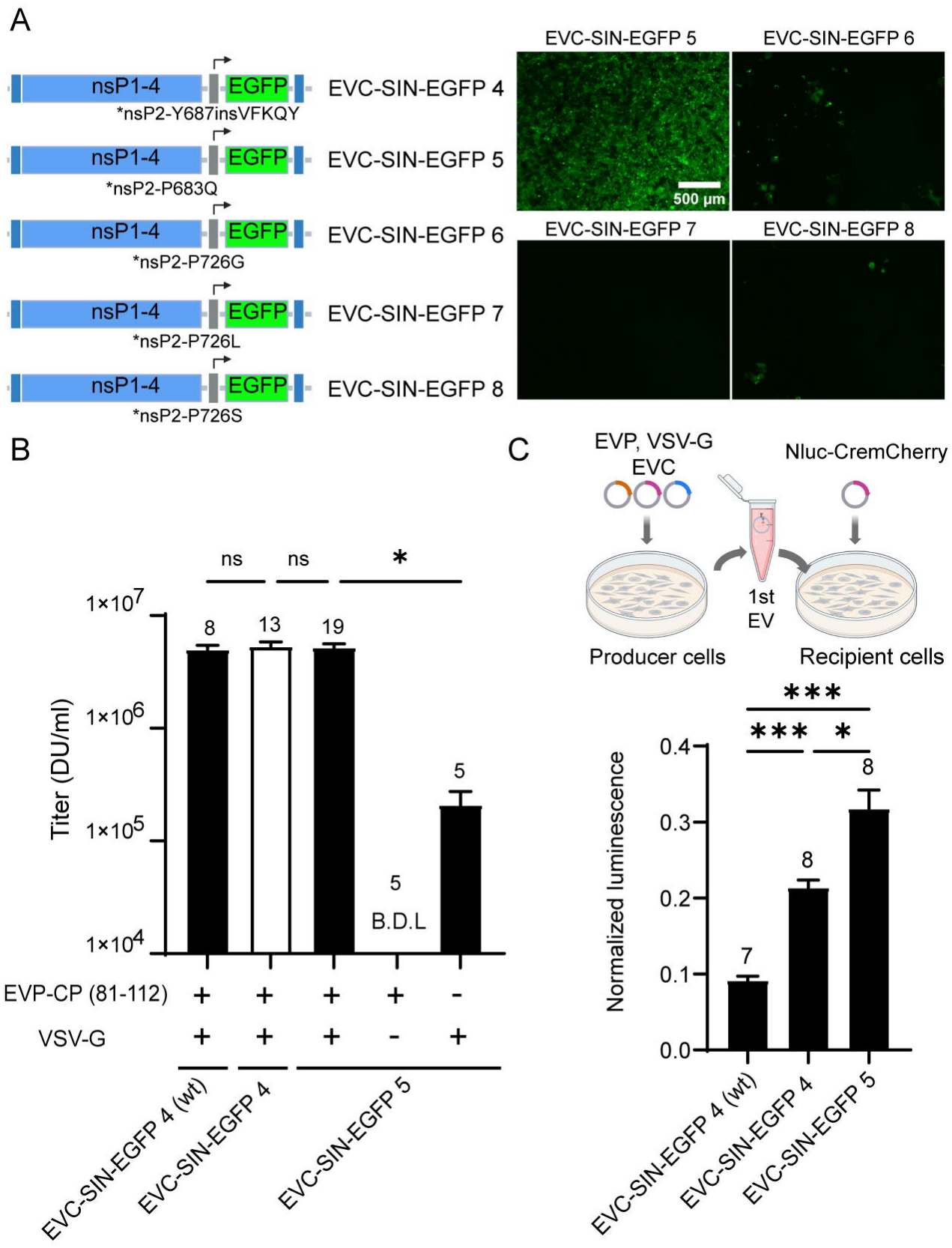
Evaluation of nsP2 variants for EV production and their effects on plasmid reporter expression following EV delivery. (A) Design of Sindbis replicons containing different nsP2 mutations and representative fluorescence images of transfected producer cells for EV production. (B) EV titers generated using replicons carrying wild-type nsP2, nsP2 with the Y687-VFKQY insertion, or nsP2 with the P683Q mutation, including EVC-SIN-EGFP 5 controls lacking either EVP or VSV-G. (C) NanoLuc activity in BHK-21 recipient cells transfected with pNluc-CremCherry (a reporter of host gene expression) and simultaneously exposed to EVs carrying the indicated replicons at equivalent estimated functional doses based on their average titers. NanoLuc activity was normalized to mock-treated cells.

To assess the effects of the nsP2 Y687-VFKQY insertion and the P683Q mutation on plasmid-driven reporter expression, which is essential for the expression of EVP and VSV-G in the engineered EV system, a direct and quantitative test of expression from a reporter plasmid was carried out. We added EVs generated from EVC-SIN-EGFP 4, EVC-SIN-EGFP 5, or EVC-SIN-EGFP 4 (wt) to recipient cells transfected with a NanoLuc reporter plasmid at equivalent estimated functional doses based on the average titers of each EV preparation across eight independent production batches. Luciferase assays revealed that all three replicons reduced NanoLuc expression relative to cells that were not transduced with a replicon EV, with EVC-SIN-EGFP 5 (P683Q) showing the least inhibition, EVC-SIN-EGFP 4 (Y687-VFKQY insertion) exhibiting an intermediate effect, and EVC-SIN-EGFP 4 (wt) showing the greatest inhibition (Fig. 4*C*). Although NanoLuc expression reflects the combined effects of transcriptional and translational inhibition, as well as cell viability, our findings are consistent with attenuation of nsP2-mediated transcriptional shutoff by both mutations (Akhrymuk et al 2018, Akhrymuk et al 2012, Frolov et al 2009, Garmashova et al 2006, Garmashova et al 2007), with P683Q showing the least inhibition. Nevertheless, all three EV-delivered replicons reduced NanoLuc expression by more than 50% relative to mock-treated cells. This substantial inhibition, even in replicons carrying nsP2 mutations associated with reduced transcriptional shutoff, suggests that additional mechanisms may contribute, including nsP3- and PKR-dependent inhibition of translation (Akhrymuk et al 2018, Gorchakov et al 2004). The weaker inhibition observed with P683Q compared with Y687-VFKQY may reflect differences in transcriptional or translational shutoff. However, because equivalent estimated functional doses do not necessarily correspond to equivalent amounts of replicon RNA delivered into recipient cells, differences in RNA delivery and subsequent amplification between the two variants may also influence the extent of these inhibitory effects.

### Development of an EV-Based Trans-Amplifying RNA System

Unlike cis-amplifying RNA replicons, trans-amplifying RNA systems separate the replicase-encoding RNA, supplied as conventional nonreplicating mRNA, from the replicon RNA encoding the GOI (Beissert et al 2020, Perkovic et al 2023, Yildiz et al 2024b). In cis-amplifying replicons, RNA replication generates additional replicase-encoding templates, creating a positive-feedback mechanism that can support exponential RNA amplification during early replication. In contrast, supplying replicase as nonreplicating mRNA uncouples replicase production from replicon amplification, limiting RNA replication by the availability of replicase and potentially reducing the extent of amplification. Previous studies demonstrated that limiting replicase availability improves host cell compatibility (Ma & Lin 2025), and that supplying replicase as conventional nonreplicating mRNA supports efficient trans-amplifying RNA expression while reducing inhibition of cellular translation (Beissert et al 2020). Limited replicase availability may therefore reduce replication-associated host shutoff and help preserve the expression of EV-packaging and fusogenic proteins required for EV production.

We first generated a trans-replicon RNA construct encoding Nluc-CremCherry (EVC-SIN-Nluc 1 (trans)). This construct incorporated a 300-nucleotide short trans-replicon (STR) sequence optimized by Beissert and colleagues as the 5′ UTR (Perkovic et al 2023), while retaining the same 3′ UTR as the cis-amplifying RNA construct. Like EVC-SIN-EGFP 5, this construct lacked both the 5′ hammerhead and 3′ HDV antigenomic ribozymes. Producer cells were cotransfected with the trans-replicon plasmid EVC-SIN-Nluc 1 (trans) and EVC-nsP1-4, a plasmid expressing conventional mRNA encoding the Sindbis virus replicase (nsP1-4) carrying the P683Q mutation in nsP2. The EVP-CP(81-112) and VSV-G expression plasmids were also included to support EV production. However, only a few scattered, brightly mCherry-positive cells were observed, without the widespread fluorescence seen in Fig. 1*D*, suggesting inefficient establishment of trans-amplifying RNA replication under these conditions (Fig. 5 *A* and *B*).

**Fig. 5.**
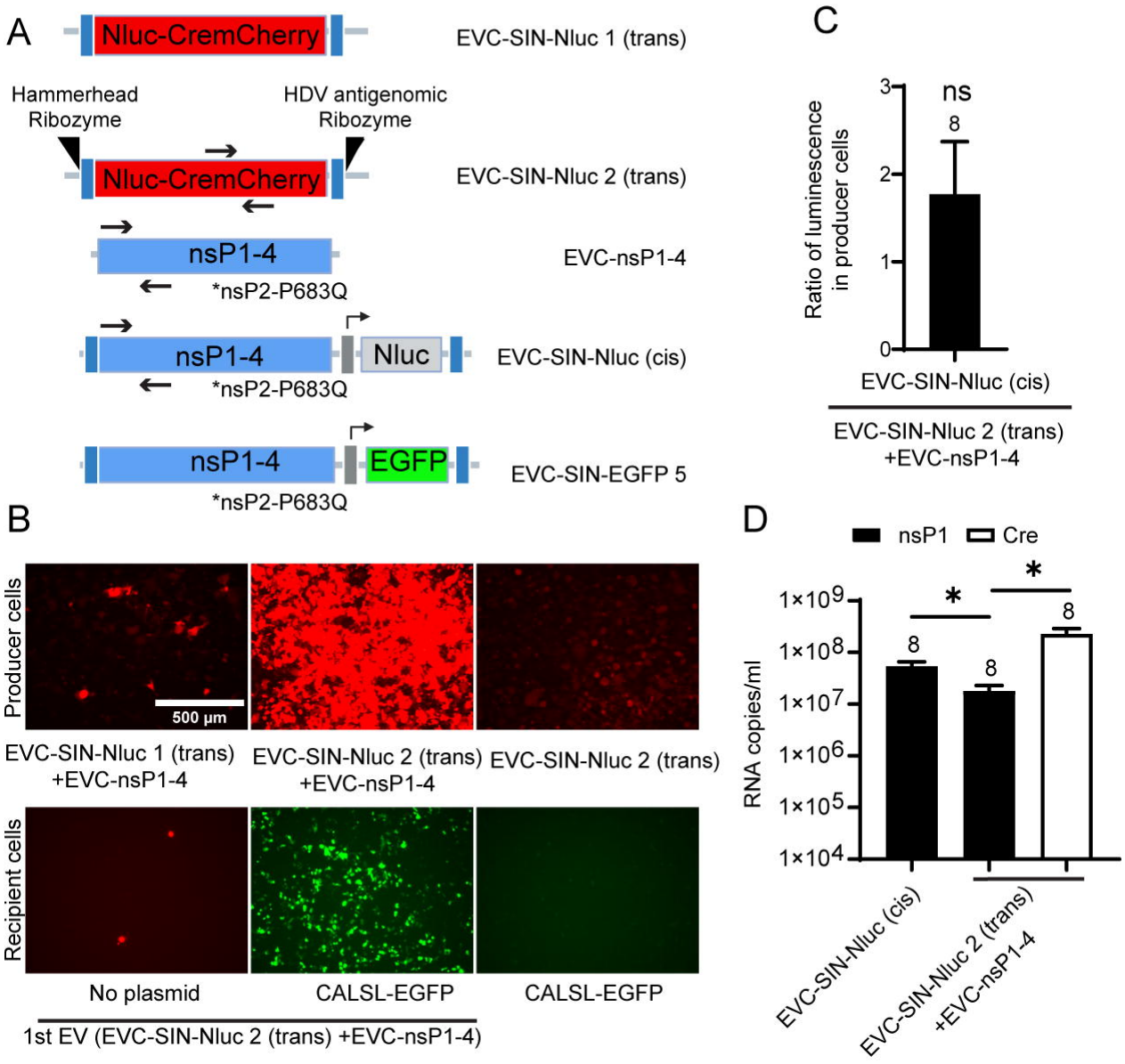
Development of an EV-based trans-amplifying RNA system. (A) Design of cis- and trans-amplifying RNA constructs used in this figure. (B) Representative fluorescence images of producer cells expressing the indicated replicons and recipient cells used for titration of EVs carrying trans-amplifying RNA, with or without the Cre-dependent reporter. (C) NanoLuc activity in producer cells at 3 days post-transfection with cis- and trans-amplifying RNA EV constructs. The ratio of NanoLuc activity between the two groups was calculated and compared with the theoretical median of 1. (D) RT-qPCR quantification of nuclease-protected RNAs containing nsP1-4 (using primers targeting nsP1) or NanoLuc (using primers targeting Cre) in producer-cell supernatants. The positions of the primer sets are indicated in Fig. 5A.

We next generated EVC-SIN-Nluc 2 (trans), which contained both terminal ribozymes, similar to EVC-SIN-EGFP 1. These ribozymes were designed to remove nonviral flanking sequences and generate authentic Sindbis virus RNA termini. Cotransfection of this trans-replicon construct (EVC-SIN-Nluc 2 (trans)) with EVC-nsP1-4, along with the packaging construct (EVP-CP(81-112)), and VSV-G plasmid, resulted in widespread mCherry-positive cells throughout the producer cell culture. In contrast, omission of the replicase-encoding plasmid resulted in only weak mCherry fluorescence, likely reflecting translation of unamplified EVC-SIN-Nluc 2 (trans) RNA transcripts (Fig. 5 *A* and *B*). These results suggest that the inclusion of terminal ribozymes substantially enhances replicase-dependent GOI expression in the trans-amplifying RNA replicons.

To compare GOI expression levels between cis- and trans-amplifying RNA replicons, we initially replaced EGFP in the cis-amplifying RNA replicon plasmid, EVC-SIN-EGFP 5, with Nluc-CreEGFP. However, this construct produced only a few weakly EGFP-positive cells in producer cell cultures. This was in contrast to the strong, widespread fluorescence observed with EVC-SIN-EGFP 5 (SI Appendix, Fig. *S2*). We hypothesized that subgenomic RNA encoding Nluc-CreEGFP could compete with full-length genomic replicon RNA for EV packaging, as suggested by the results in Fig. 2*D*. This competition may arise from RNA sequences recognized by CP(81-112) that are present in Nluc-CreEGFP but absent from EGFP. We therefore generated another cis-amplifying replicon plasmid (EVC-SIN-Nluc (cis)) by replacing EGFP with NanoLuc alone. Although NanoLuc activity cannot be used to determine EV titers, it provides a sensitive quantitative readout of GOI expression. Therefore, we used EVC-SIN-Nluc (cis) to compare GOI expression between the cis- and trans-amplifying systems, while retaining EVC-SIN-EGFP 5 as a reference for comparing EV titers.

Using these constructs, we first assessed whether the cis- and trans-amplifying systems achieved comparable levels of GOI expression in producer cells. Producer cells were cotransfected with EVP-CP(81-112) and VSV-G expression plasmids, together with either the cis-replicon plasmid EVC-SIN-Nluc (cis) or a combination of the trans-replicon plasmid EVC-SIN-Nluc 2 (trans) and the replicase expression plasmid EVC-nsP1-4. NanoLuc activity was measured 3 days post-transfection. The ratio of luminescence between the cis- and trans-amplifying constructs, calculated for each experimental batch, was not significantly different from 1, indicating comparable NanoLuc expression levels in producer cells (Fig. 5 *A and C*). We then quantified nuclease-protected RNA in producer cell supernatants by RT-qPCR. We reasoned that protected RNA molecules were likely associated with EVs. The cis-amplifying system exhibited significantly higher levels of replicase RNA than the trans-amplifying system. In contrast, within the trans-amplifying system, the trans-replicon RNA was approximately 13-fold more abundant than the replicase RNA (Fig. 5*D*). This imbalance may limit the availability of replicase for trans-replicon amplification in recipient cells.

We next evaluated EV-mediated delivery of trans-amplifying RNA by applying serially diluted EV-containing supernatants to BHK-21 recipient cells. Only a few brightly mCherry-positive cells were observed in the first well, which received 10 μL of EV-containing supernatant, suggesting limited RNA amplification following EV-mediated delivery. Given the imbalance in RNA abundance described above, we hypothesized that recipient cells receiving trans-replicon RNA may receive insufficient replicase-encoding mRNA to support efficient trans-amplification. To assess functional RNA delivery using a more sensitive assay, we transfected recipient cells with a Cre-dependent EGFP reporter (CALSL-EGFP) before EV addition, as the assay of Cre activity is very sensitive (Ma et al 2026). Bright EGFP fluorescence was observed in cells receiving EV-containing supernatants but not in cells transfected with the reporter plasmid alone (Fig. 5*B*). Using this assay, the EV titer reached approximately 80% of that obtained with the cis-amplifying construct, EVC-SIN-EGFP 5 (Fig. 6 *F and G*). Together, these results suggest that the trans-amplifying RNA system supports efficient RNA delivery, although RNA amplification in recipient cells is limited.

**Fig. 6.**
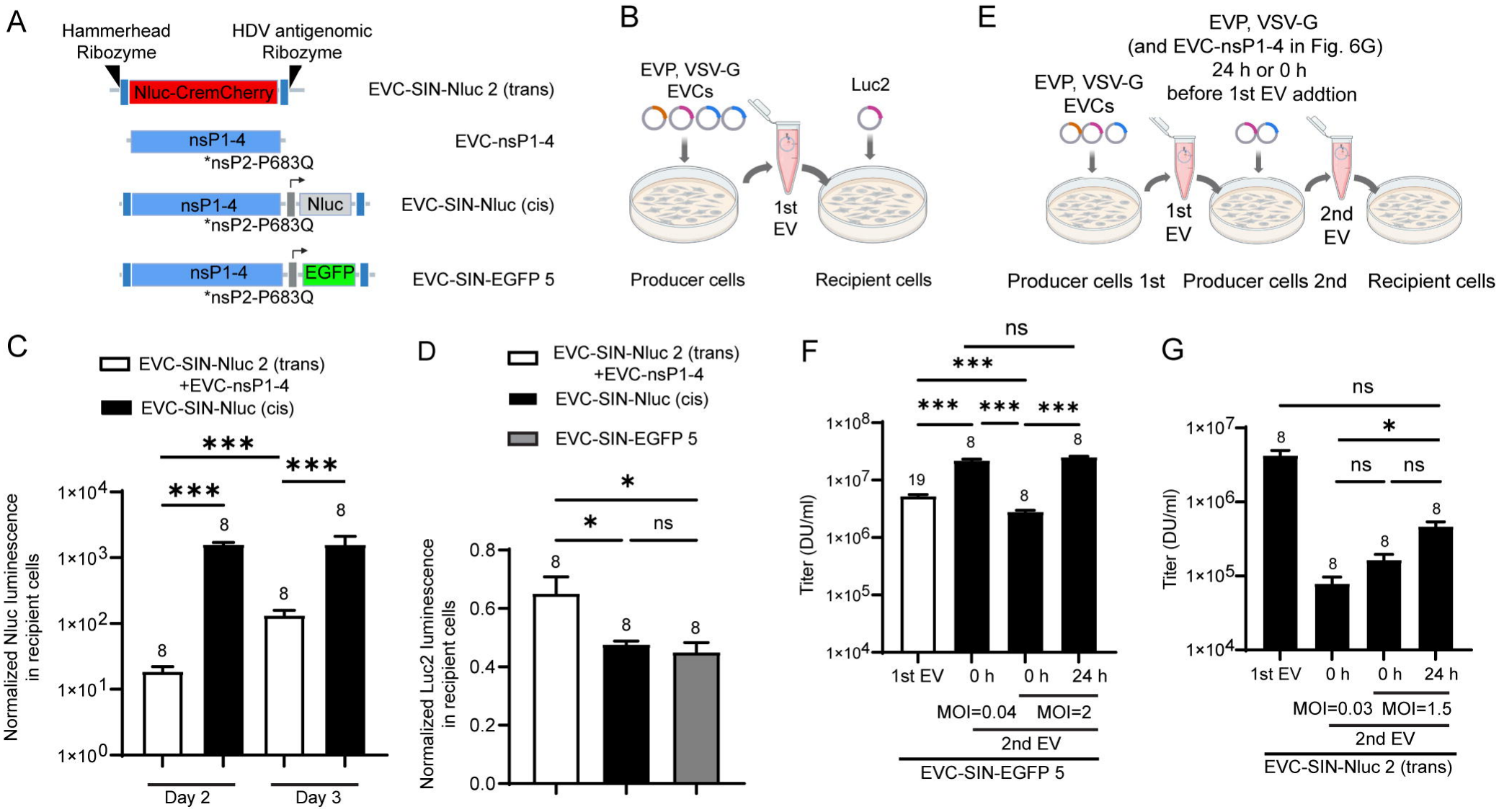
Comparison of EV-mediated delivery of cis- and trans-amplifying RNA. (A) Design of cis- and trans-amplifying RNA constructs used in this figure. (B) Experimental schematic of EV-mediated RNA delivery and plasmid-driven firefly luciferase expression in recipient cells. (C) NanoLuc activity in recipient cells at 2 and 3 days post-EV addition, normalized to mock-treated cells. (D) Firefly luciferase activity in recipient cells at 2 days post-EV addition, normalized to mock-treated cells. (E) Experimental schematic of secondary EV production. (F and G) Titers of primary EVs and secondary EVs produced following delivery of cis-amplifying (F) or trans-amplifying (G) RNA-containing primary EVs at different MOIs and time points.

### Comparison of Protein Expression and Secondary EV Production Between Cis- and Trans-Amplifying RNA Systems

Having established EV-mediated delivery of trans-amplifying RNA, we next compared GOI expression and inhibition of cellular gene expression following EV-mediated delivery of cis- and trans-amplifying RNAs. BHK-21 recipient cells were treated with equal volumes (100 μL) of producer cell supernatants containing EVs carrying either cis- or trans-amplifying RNA encoding NanoLuc. To assess the inhibitory effects of replicon activity on plasmid-driven gene expression, recipient cells were also transfected with a separate plasmid encoding firefly luciferase (Luc2) at the time of EV addition (Fig. 6 *A* and *B*). Thus, NanoLuc activity served as a measure of replicon-driven protein expression, whereas Luc2 activity served as a measure of plasmid-driven protein expression. NanoLuc activity was measured at 2 and 3 d after EV addition, and Luc2 activity was measured at 2 d, as in Fig. 4*C*. The cis-amplifying RNA system produced approximately 1,600-fold higher NanoLuc activity than mock treatment at both time points, whereas the trans-amplifying RNA system produced approximately 20- and 130-fold increases at 2 and 3 d, respectively (Fig. 6*C*). These results indicate lower GOI expression from the trans-amplifying RNA system.

Despite its lower NanoLuc expression, the trans-amplifying RNA system caused less inhibition of plasmid-driven Luc2 expression than the cis-amplifying RNA system. However, Luc2 activity remained approximately 40% lower than that in cells that were mock treated with culture medium without EVs. Cis-amplifying RNA replicons encoding either EGFP or NanoLuc caused similar degrees of Luc2 inhibition, suggesting that this inhibitory effect was independent of the GOI encoded by the replicon (Fig. 6*D*). Together, these findings indicate that, compared with cis-amplifying RNA, trans-amplifying RNA produces lower levels of the encoded protein but interferes less with cellular gene expression.

Given the reduced inhibition of plasmid-driven reporter expression by EVs carrying trans-amplifying RNA compared with cis-amplifying RNA, we hypothesized that this difference might influence secondary EV production by affecting the expression of the packaging plasmid (EVP) and VSV-G in secondary producer cells. To test this hypothesis, we compared secondary EV production using primary EVs at low and high MOIs, following an experimental design similar to that shown in Fig. 3*C*. For the cis-amplifying group, simultaneous addition of a high MOI of primary EVs and transfection of helper plasmids resulted in an approximately eightfold reduction in secondary EV titers compared with low-MOI delivery. In contrast, delaying high-MOI primary EV addition until 24 hours after helper plasmid transfection restored secondary EV titers (Fig. 6 *E and F*). This result suggests that simultaneous high-MOI EV delivery with helper plasmids may inhibit helper plasmid expression before sufficient EVP and VSV-G proteins accumulate. Notably, for EVC-SIN-EGFP 4, which carries the nsP2 Y687-VFKQY insertion, secondary EV titers approached those of the corresponding primary EVs when primary EVs were added at a low MOI simultaneously with helper-plasmid transfection (Fig. 3*C*). In contrast, under the same MOI and timing conditions, EVC-SIN-EGFP 5, which carries the nsP2 P683Q mutation, yielded secondary EV titers approximately fourfold higher than those of its corresponding primary EVs. We hypothesize that this improvement might be associated with the reduced inhibition of plasmid-driven reporter expression observed with EVC-SIN-EGFP 5 (Fig. 4*C*), potentially allowing more efficient expression of EVP and VSV-G and thereby enhancing secondary EV production.

In contrast, for the trans-amplifying group (EVC-SIN-Nluc 2 (trans)), simultaneous addition of primary EVs and helper plasmid transfection resulted in higher secondary EV titers at a high MOI than at a low MOI, although the difference was not statistically significant. When high-MOI primary EV addition was delayed until 24 hours after helper plasmid transfection, secondary EV titers were significantly higher by approximately sixfold than those obtained with simultaneous low-MOI delivery (Fig. 6*G*). These results suggest that secondary EV production in the trans-amplifying system may be limited by the probability of delivering both the nsP1-4-encoding mRNA and the trans-replicon RNA into the same recipient cell, a requirement that is more likely to be satisfied at higher MOI, thereby facilitating the initiation of RNA amplification and subsequent EV production. In addition, delaying primary EV addition by 24 hours may allow greater accumulation of EV-packaging and fusogenic proteins compared with simultaneous delivery, resulting in higher secondary EV yields.

### Comparison of Protein Expression and Recipient-Cell Viability Following EV-Mediated Delivery of Conventional mRNA and Cis- and Trans-Amplifying RNA

Having characterized the EV-mediated delivery of cis- and trans-amplifying RNA replicons, we next compared their protein expression levels with those of conventional mRNA following EV-mediated delivery. To increase the probability of delivering both replicase-encoding mRNA and trans-replicon RNA into the same recipient cell, we concentrated producer-cell supernatants containing EVs packaged with trans-amplifying RNA. EV preparations containing cis-amplifying RNA or conventional Nluc-CreEGFP mRNA (EVC-Nluc-CreEGFP) were similarly concentrated for comparison. We also generated and concentrated EVs carrying only nsP1-4-encoding mRNA to investigate whether supplementation with additional replicase-containing EVs could further increase the likelihood of co-delivery, thereby enhancing trans-amplification and GOI expression (Fig. 7 *A and B)*. Nuclease-protected RNA copy numbers per milliliter in the concentrated samples were quantified by RT-qPCR, and the numbers of NanoLuc-containing RNA copies administered to recipient cells were approximately matched between the conventional mRNA and trans-amplifying RNA groups (Fig. 7*C*). Compared with the corresponding conditions in Fig. 6*C*, the administered NanoLuc-containing RNA copy numbers increased by approximately 2.5-fold and 3-fold in the trans-amplifying and cis-amplifying RNA groups, respectively.

**Fig. 7.**
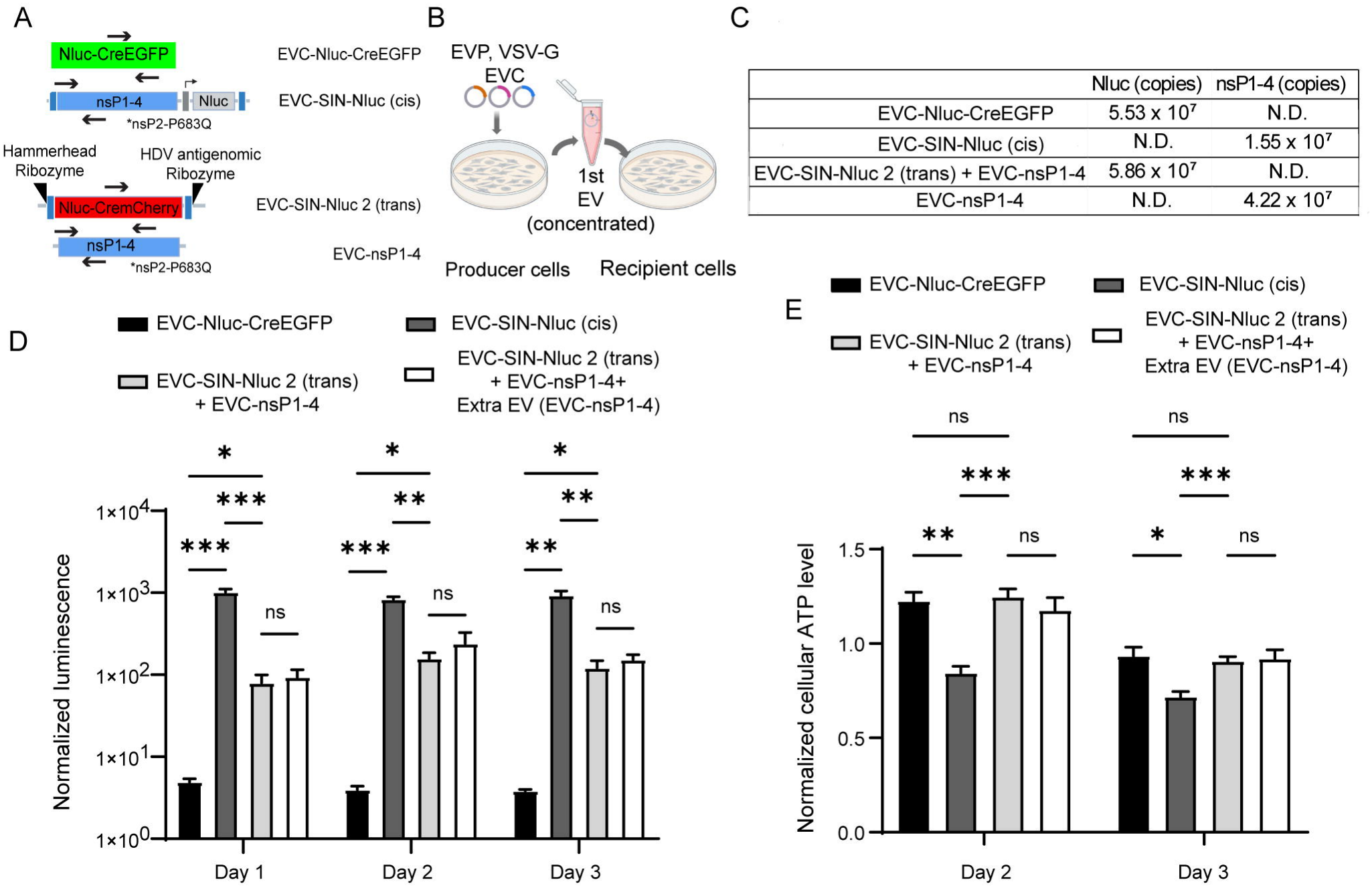
Comparison of protein expression and cell viability following EV-mediated delivery of conventional and self-amplifying RNA. (A) Design of conventional nonreplicating mRNA (EVC-Nluc-CreEGFP and EVC-nsP1-4), cis-amplifying RNA, and trans-amplifying RNA constructs. (B) Experimental schematic of concentrated EV delivery. (C) RNA copy numbers administered per well of recipient cells, determined by RT-qPCR quantification of nuclease-protected RNA in concentrated EV preparations. N.D., not determined. The positions of the two primer sets targeting nsP1 and Cre are indicated in Fig. 7A. (D) NanoLuc activity in BHK-21 recipient cells at 1, 2, and 3 days post-EV addition, normalized to mock-treated cells (n = 6). (E) Recipient cell viability assessed by measuring cellular ATP levels using a luminescence-based assay at 2 and 3 days post-EV addition, normalized to mock-treated cells (n = 6).

Recipient cells were harvested at 1, 2, and 3 days post-EV addition to assess GOI expression over time using NanoLuc assays. Two-way repeated-measures ANOVA revealed a significant effect of EV groups, but no significant effect of time or interaction between EV groups and time. Tukey’s multiple comparisons test showed that the cis-amplifying RNA group exhibited significantly higher NanoLuc activity than all other groups at each time point, with similar >200-fold increases compared with the conventional mRNA group at 1, 2, and 3 days, respectively. The trans-amplifying RNA group also showed enhanced NanoLuc activity, with 16-, 39-, and 30-fold increases over the conventional mRNA group at the corresponding time points. Supplementation with additional replicase-containing EVs further increased NanoLuc activity by less than twofold, but this increase was not statistically significant (Fig. 7*D*).

Recipient cell viability was assessed at 2 and 3 days post-EV addition using a luminescence-based assay measuring cellular ATP levels. Two-way repeated-measures ANOVA revealed significant effects of time, EV groups, and their interaction. Tukey’s multiple comparisons test showed that the cis-amplifying RNA group exhibited significantly lower cellular ATP levels than all other groups at both time points, whereas no significant differences were observed among the conventional mRNA, trans-amplifying RNA, and trans-amplifying RNA supplemented with additional replicase-containing EVs groups (Fig. 7*E*).

Together, these results demonstrate that EV-mediated delivery of cis-amplifying RNA achieves substantially higher GOI expression than trans-amplifying RNA or conventional mRNA but is associated with reduced recipient cell viability. In contrast, trans-amplifying RNA enhances GOI expression relative to conventional mRNA while maintaining comparable recipient cell viability.

## Discussion

RNA delivery is emerging as an effective strategy for genetic therapies. Various delivery platforms have been developed, each with distinct advantages and limitations in terms of delivery efficiency, targeting, toxicity, and manufacturing. We previously developed a humanized EV platform for conventional mRNA delivery. In this study, we extended this platform to the delivery of saRNAs. We demonstrated functional EV-mediated delivery of both cis-amplifying RNA, which encodes its own replicase, and trans-amplifying RNA, for which the replicase is supplied as a separate conventional mRNA.

Replicon constructs that were transfected as plasmids into producer cells provided an unexpected finding. Constructs supporting more efficient initiation of RNA amplification following plasmid transfection did not necessarily generate higher EV titers. A construct containing both the 5′ hammerhead and 3′ HDV antigenomic ribozymes (EVC-SIN-EGFP 1), produced the greatest EGFP-positive area in producer cells following transfection with the replicon plasmid alone. However, this construct yielded the lowest EV titers. In contrast, a construct which retained the nonviral flanking sequences (EVC-SIN-EGFP 4), showed the lowest replicon initiation efficiency but generated the highest EV titers. The removal of nonviral terminal sequences by ribozymes is expected to facilitate alphavirus replicon initiation by generating authentic RNA termini (Dubensky et al 1996, Rice et al 1987). However, efficient replicon initiation may also accelerate the inhibition of host cell transcription and translation (Akhrymuk et al 2018, Akhrymuk et al 2012, Garmashova et al 2007), thereby reducing the expression of EV packaging components and VSV-G, required for EV production.

We propose that cells undergoing early replicon amplification produce fewer functional EVs because replicon amplification suppresses gene expression from the helper plasmids, thereby limiting the accumulation of EVP and VSV-G (Fig. 8*A*). In contrast, cells that do not initiate replicon amplification shortly after transfection may accumulate helper proteins and subsequently produce more functional EVs upon receiving replicon RNA delivered by EVs from neighboring cells (Fig. 8*B*). Thus, the lower initiation efficiency of the construct without 5’ and 3’ ribozymes (EVC-SIN-EGFP 4) may allow more cells to contribute to secondary EV production, potentially explaining its higher EV titer. Consistent with this hypothesis, low-MOI delivery of primary EVs concurrently with helper-plasmid transfection generally yielded higher secondary EV titers than high-MOI delivery. However, delaying high-MOI delivery until 24 hours after helper-plasmid transfection increased secondary EV production, suggesting that helper-protein accumulation before replicon initiation is important for efficient EV production.

**Fig. 8.**
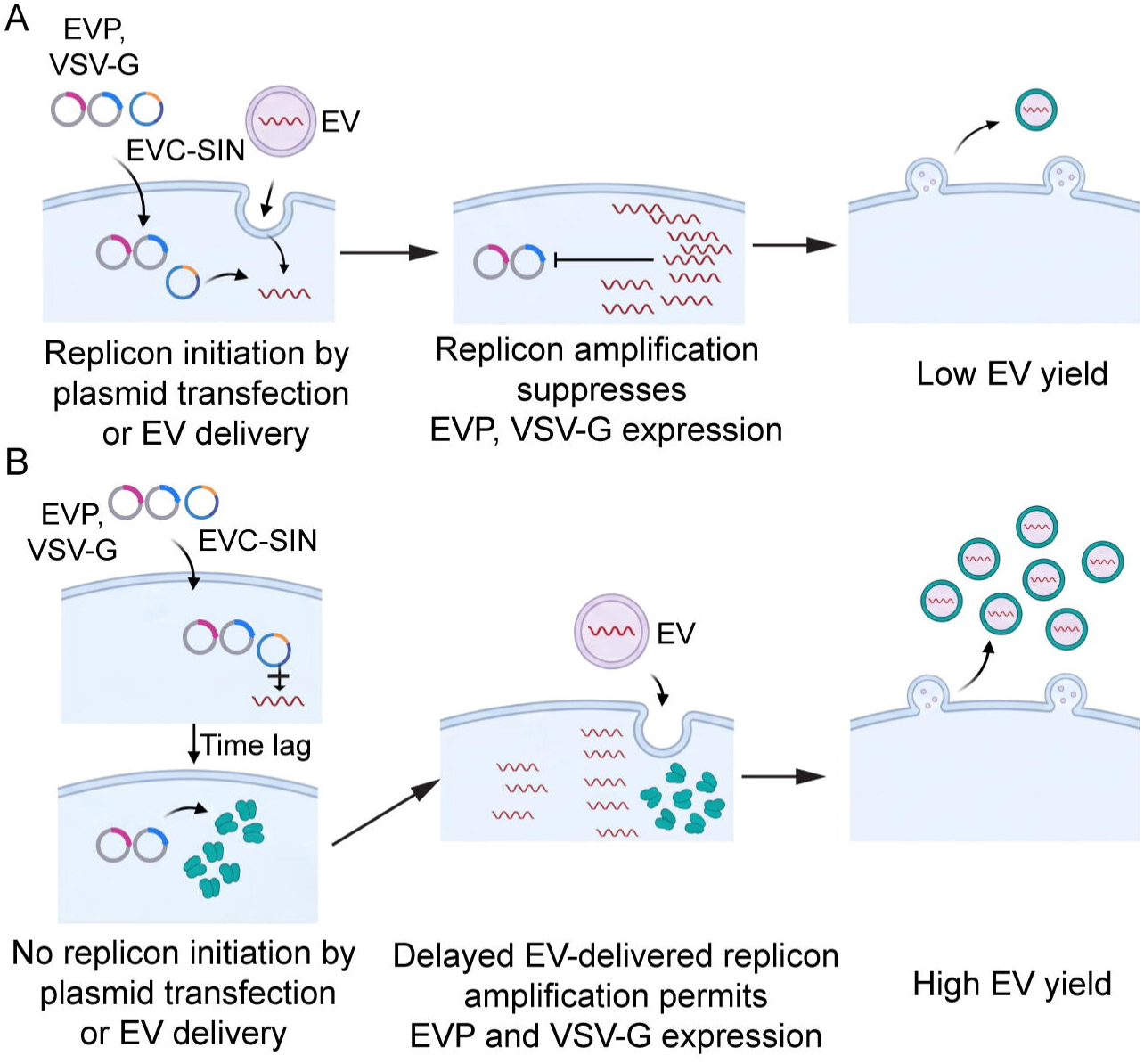
Proposed model explaining low- and high-yield EV production. (A) Early replicon amplification after EVC-SIN plasmid transfection or EV-mediated RNA delivery inhibits expression from EVP and VSV-G helper plasmids, reducing functional EV yields. (B) When replicon amplification is delayed, helper proteins accumulate first. Replicon RNA subsequently delivered by EVs released from neighboring cells or added later has less impact on helper-protein availability, enabling higher functional EV yields.

In the trans-amplifying system, the replicase is encoded by a conventional nonreplicating mRNA rather than by the replicon itself. Replicon amplification may therefore be more limited, with a delayed and reduced inhibitory effect on helper-protein expression compared with the cis-amplifying system. Consistent with this possibility, the higher replicon initiation efficiency of EVC-SIN-Nluc-2 (trans) did not reduce EV titers. Similarly, high-MOI delivery of primary EVs concurrently with helper-plasmid transfection did not decrease secondary EV titers. Delaying high-MOI delivery until 24 hours after helper-plasmid transfection further increased secondary EV production, potentially by allowing additional helper-protein accumulation. Together, these findings suggest that coordinating the timing of replicon amplification and helper-protein expression is important for efficient EV production.

Given the importance of replicon-associated host shutoff in our proposed model, we also investigated whether reducing this inhibition through nsP2 mutations could improve functional EV production. Sindbis virus nsP2 plays a role in host transcriptional inhibition, and several nsP2 mutations have been identified that impair this inhibitory activity (Akhrymuk et al 2018, Frolov et al 2009). In our experiments, both the P683Q mutation and the Y687-VFKQY insertion reduced the inhibition of plasmid-driven reporter expression compared with wild-type nsP2, but neither significantly increased functional EV titers. One possible explanation is that reducing transcriptional inhibition alone may be insufficient if strong translational shutoff continues to limit EVP and VSV-G production (Akhrymuk et al 2018, Gorchakov et al 2004).

Trans-amplifying RNA provides an alternative strategy for controlling replicase activity by separating replicase-encoding mRNA from replicon RNA. Beissert et al. (2020) demonstrated that replicase supplied by conventional nonreplicating mRNA supported GOI protein expression comparable to cis-amplifying RNA while causing less inhibition of cellular translation (Beissert et al 2020). Perkovic et al. (2023) further simplified the trans-replicon by removing unnecessary viral sequences, including the subgenomic promoter, to generate a short trans-replicon (STR) that allows GOI expression directly from amplified genomic RNA (Perkovic et al 2023). Using this STR-based trans-amplifying system, we observed GOI expression comparable to cis-amplifying RNA following direct plasmid transfection in producer cells but substantially lower expression following EV-mediated delivery in recipient cells. This difference may reflect the additional requirement for both replicase-encoding mRNA and trans-replicon RNA to reach the same recipient cell. RT-qPCR analysis revealed approximately 13-fold more trans-replicon RNA than replicase-encoding mRNA in the nuclease-protected extracellular fraction. However, supplementation with additional replicase-containing EVs increased NanoLuc activity by less than twofold without reaching statistical significance. These findings suggest that efficient trans-amplification may depend not only on the delivery of both RNA components into the same cell but also on their spatial proximity and temporal coordination in the cytosol, allowing newly synthesized replicase to access and amplify trans-replicon RNA. Co-packaging both RNAs within the same EV may therefore be more effective than delivery by separate EVs, although this possibility remains to be tested.

Comparison of concentrated EV preparations further demonstrated the different expression capacities of conventional mRNA and the two amplifying RNA systems. Cis-amplifying RNA produced approximately 200-fold higher NanoLuc activity than conventional mRNA across three time points, whereas trans-amplifying RNA produced a 16- to 39-fold increase. However, the greater expression from cis-amplifying RNA was accompanied by reduced cellular ATP levels, consistent with the cytopathic effects associated with Sindbis replication. Similar differences in cellular compatibility have been reported by Beissert et al. (2020), suggesting that separating replicase expression from RNA amplification may reduce replicon-associated cytotoxicity. Importantly, only 1 µL of the 250 µL concentrated EVs carrying trans-amplifying RNA was administered to match the NanoLuc-encoding RNA copy number delivered in the conventional mRNA group, leaving substantial room for dose increase. Previous studies have shown that increasing cis-amplifying RNA doses from 2 to 32 nM produced similar GOI expression levels (Beissert et al 2020). Therefore, increasing the dose of EV-delivered trans-amplifying RNA may further enhance GOI expression level and narrow the difference between cis- and trans-amplifying systems. Whether higher doses can achieve this improvement while preserving recipient cell viability remains to be determined.

By eliminating subgenomic RNA production, the STR design also eliminates competition between subgenomic and full-length genomic RNA for EV packaging. Although our cis-amplifying replicons supported functional EV delivery of EGFP or NanoLuc individually, the longer Nluc-CreEGFP construct produced only sparse and weak EGFP-positive cells in producer-cell cultures. This may reflect inefficient packaging and EV-mediated transfer of full-length genomic replicon RNA following initial amplification, limiting its spread to neighboring cells. In contrast, the STR-based trans-amplifying system supported amplification and expression of Nluc-CremCherry, suggesting that this approach may enable functional delivery of larger GOIs that are poorly delivered using cis-amplifying replicons.

More broadly, the engineered EV platform may also address limitations of existing saRNA delivery systems. Unlike conventional LNP-based delivery, which typically requires *in vitro* transcription and formulation of long saRNA molecules, the DNA-launched replicon system enables replicon RNA production and packaging directly in producer cells, eliminating the need for *in vitro* RNA synthesis. Furthermore, conventional VRPs require alphavirus structural proteins supplied by helper RNAs, which can recombine with replicon RNA to generate replication-competent viruses (Hajjou et al 1996, Hick et al 2024a, Hick et al 2024b, Hyvarinen et al 2013, Kamrud et al 2010, Raju et al 1995, Weiss & Schlesinger 1991). In contrast, the engineered EV system for cis- and trans-amplifying RNA delivery uses helper proteins expressed from conventional mRNAs transcribed in the nucleus. Unlike alphavirus VRP helper RNAs, these transcripts lack the viral cis-acting replication elements required for recognition and amplification by the alphavirus replicase. One possible mechanism of RNA recombination is replicase-mediated template switching, which requires RNA templates to be accessible to the same replication machinery, potentially within membrane-associated replication compartments known as spherules (Hajjou et al 1996, Hick et al 2024b, Raju et al 1995). Because the EV helper mRNAs used here are not expected to undergo alphavirus replicase-mediated amplification in spherules, their participation in this recombination pathway is likely reduced. Furthermore, in the trans-amplifying RNA system, the replicase is also supplied as a conventional mRNA, further reducing the risk of recombination (Hick et al 2024a). Nevertheless, nonhomologous recombination and other unintended RNA interactions cannot be completely excluded.

Because vaccine development is a major potential application of EV-delivered self-amplifying RNA, the immunological safety of EV packaging components warrants further investigation. Our engineered EVP contains human-derived protein domains, including ENTH, CLYBL, and EABR, which could potentially contribute to autoimmune responses in the inflammatory environment associated with vaccination. Future studies should explore dehumanized EVP designs as an alternative. The modular architecture of our EV platform will facilitate the systematic replacement of human-derived components with nonhuman counterparts and their subsequent optimization to maintain efficient functional RNA delivery.

Together, by demonstrating functional EV-mediated delivery of both cis- and trans-amplifying RNA, this work provides a foundation for further development of EV-based delivery systems to achieve enhanced protein expression at lower RNA doses, with potential applications in vaccines against infectious diseases and cancer, as well as other RNA therapeutics.

## Materials and Methods

### Plasmids

All plasmids were constructed by Gibson assembly. The cis-amplifying Sindbis virus-derived replicon constructs, EVC-nsP1-4, and the cis-acting elements of the trans-amplifying replicon (except for the 5’ short trans-replicon (STR) sequence described below) were generated based on pJK100 pSinEGdsp (Addgene #79785). Replicon sequences were cloned downstream of the CAG promoter to generate DNA-launched self-amplifying RNA expression vectors. To investigate the effects of nsP2 mutations, a five-amino-acid insertion (VFKQY) immediately after residue Y687 and individual mutations P683Q, P726G, P726L, and P726S were introduced into the replicon backbone. To generate authentic replicon RNA termini, a hammerhead ribozyme (5’-AGACCCAAGCTGGCTAGACCGTCAATCTGATGAGTCCGTGAGGACGAAACCCGGCGTACCGGGTC-3’) and a HDV antigenomic ribozyme (5’-GGGTCGGCATGGCATCTCCACCTCCTCGCGGTCCGACCTGGGCATCCGAAGGAGGACGCACGTCCACTCGGATGGCTAAGGGAGAGCCA-3’) were introduced immediately upstream of the replicon 5’ end and downstream of the replicon 3’ end, respectively. The STR sequence used in EVC-SIN-Nluc 1(trans) and EVC-SIN-Nluc 2(trans) were synthesized by Integrated DNA Technologies (IDT) based on a previously published sequence (Perkovic et al 2023). The λN-based EV packaging plasmid pEVP-λN (previously designated pEVP-15, Addgene #254819) and the conventional mRNA expression plasmid pEVC-Nluc-CreEGFP (previously designated pEVC-6, Addgene #254814) were described in our previous study (Ma et al 2026). The conventional mRNA expression plasmid pEVC-Nluc-CremCherry was generated by replacing EGFP with mCherry in pEVC-6. The Cre-dependent EGFP reporter plasmid pCALSL-EGFP was generated by replacing DsRed with EGFP in pCALSL-DsRed (Addgene #254812). The sequence encoding the 32-amino-acid RNA-binding peptide (KPKKPKTQEKKKKQPAKPKPGKRQRMALKLEA; residues 81-112) of the Sindbis virus capsid protein was used to generate pEVP-CP(81-112) by replacing the tandem λN in pEVP-15 (Addgene #254819). The VSV-G (Indiana strain) expression plasmid was a kind gift from Dr. Christopher L. Parks. The TK-Luc2 plasmid was obtained from Promega (E5061). All new constructs were verified by whole-plasmid sequencing and will be deposited in Addgene.

### Cell culture

293T cells (ATCC CRL-3216) and BHK-21 cells (Kerafast, EH1011) were maintained in Dulbecco’s modified Eagle’s medium (DMEM, high glucose, 11995065, Thermo Fisher Scientific) supplemented with 10% heat-inactivated fetal bovine serum (FBS, 10437028, Thermo Fisher Scientific) and 1% penicillin-streptomycin (15140-163, Invitrogen) at 37 °C in a humidified atmosphere containing 5% CO₂. 293T cells were used to produce EVs carrying conventional Nluc-CreEGFP mRNA, as described previously (Ma et al 2026). All other experiments were performed using BHK-21 cells.

### Production and concentration of EVs

BHK-21 producer cells were cultured in 24-well plates and cotransfected with an EV packaging plasmid (200 ng/well), a VSV-G expression plasmid (100 ng/well), and either a Sindbis cis-amplifying replicon expression plasmid (200 ng/well) or a trans-replicon expression plasmid (200 ng/well) together with the conventional EVC-nsP1-4 expression plasmid (200 ng/well) using linear PEI (25 kDa, 23966; Polysciences) at a DNA:PEI mass ratio of 1:6. Producer cells were maintained in 1 mL of DMEM supplemented with 10% FBS and 1% penicillin-streptomycin per well at 32 °C and 3% CO₂. Primary EV-containing supernatants were collected 3 days later unless otherwise indicated. EV-containing supernatants were either used immediately or stored at −80 °C for later use.

For secondary EV production, BHK-21 recipient cells were transfected with VSV-G (100 ng/well) and EVP-CP(81-112) (200 ng/well) expression plasmids, together with EVC-nsP1-4 (200 ng/well) for the trans-amplifying replicon, and received primary EV-containing supernatants at the indicated MOIs. The estimated MOIs were calculated based on the average functional EV titers across eight independent production batches and an estimated cell number of 2.8 × 10 cells per well at the time of EV addition. Primary EVs were added either simultaneously with helper-plasmid transfection or 24 h later. Cells were maintained under the same culture conditions as described above, and supernatants containing secondary EVs were collected 3 days after transfection.

For experiments using concentrated EVs, 293T producer cells were used to generate EVs carrying conventional Nluc-CreEGFP mRNA, whereas BHK-21 producer cells were used for all other EV preparations. Both cell types were cultured in 15-cm dishes and transfected with plasmid amounts scaled up from 200 ng/well to 15 μg/dish for EVP and EVC constructs and from 100 ng/well to 7.5 μg/dish for VSV-G. The production medium volume was increased to 20 mL per dish, while all other conditions remained unchanged. For EVs carrying conventional Nluc-CreEGFP mRNA, approximately 33.5 mL of culture supernatant was layered over a 5 mL 20% (wt/vol) sucrose cushion and ultracentrifuged at 21,000 rpm for 1.5 h at 4 °C using an SW32Ti rotor (Beckman Coulter). EV pellets were resuspended in 100 μL of DMEM per tube. For EVs carrying cis- or trans-amplifying RNA replicons, approximately 38.5 mL of culture supernatant was ultracentrifuged at 25,000 rpm for 1.5 h at 4 °C without a sucrose cushion. The supernatant was removed after each round, and the EV pellets were retained in the same tubes for four consecutive rounds of ultracentrifugation. Approximately 150 mL of culture supernatant was concentrated and the final EV pellets were resuspended in approximately 250 μL of DMEM. The concentrated EV preparations were aliquoted and stored at −80 °C until use.

### EV titration assay and Quantification of EGFP-Positive Area

Functional EV titers were determined using BHK-21 recipient cells cultured in 1 mL of DMEM supplemented with 5% FBS and 1% penicillin-streptomycin at 37 °C and 5% CO₂. EV-containing supernatants were serially diluted 10-fold and added to recipient cells, with the first well receiving 10 μL of undiluted EV-containing supernatant. EGFP-positive cells were counted directly under an inverted fluorescence microscope at 2 days post-EV addition. To assess secondary EV production in Fig. 1*D*, recipient cells were cotransfected with EVP-λN (200 ng/well) and VSV-G (100 ng/well) expression plasmids at the time of EV addition, and the formation of EGFP-positive colonies was subsequently examined by fluorescence microscopy 2 days later. For EVs carrying trans-amplifying RNA, recipient cells were transfected with a Cre-dependent EGFP reporter plasmid (pCALSL-EGFP, 200 ng/well) before EV addition and cultured in 0.5 mL of serum-free DMEM at 37 °C and 5% CO₂, using an assay adapted from our previous study (Ma et al 2026). Functional EV titers were calculated from EGFP-positive cell counts and the corresponding dilution factors and expressed as functional delivery units per milliliter (DU/ml).

To quantify the percentage of EGFP-positive area in Fig. 1*E*, BHK-21 cells were individually transfected with EVC-SIN-EGFP 1-4. At 3 days post-transfection, three fluorescence images were acquired per condition using an inverted fluorescence microscope. The percentage of EGFP-positive area in each image was quantified using ImageJ, and the mean of the three measurements was used for analysis.

### Quantification of nuclease-protected extracellular RNA by RT-qPCR

EV-containing producer-cell supernatants were treated with Benzonase nuclease (E1014; Sigma-Aldrich) to remove accessible extracellular nucleic acids, as described previously (Ma et al 2026). Total RNA was extracted from treated samples using the TRIzol™ LS Reagent (ThermoFisher Scientific, 10296028), and reverse transcription was performed using SuperScript III Reverse Transcriptase (ThermoFisher Scientific, 18080085) using a gene-specific primer targeting nsP1 (5’-CACACAGGGAACGATACCCGTTC-3’) or Cre (5’-GAGTCCAGGTTTCTGATGTAGTTC-3’).

RNA copy numbers were quantified by quantitative PCR using PowerUp SYBR Green Master Mix (ThermoFisher Scientific, 4368577) on a CFX96 real-time PCR instrument (Bio-Rad), as described previously (Ma et al 2026). Gene-specific primers targeting Sindbis virus nsP1 (F: 5′-TGAAACACCATCGCTCTGCTTTC-3′; R: 5′-TGAACTGGGTGGTGTCGAAG-3′) were used to quantify EVC-SIN-Nluc (cis) and EVC-nsP1-4. Gene-specific primers targeting Cre (F: 5′-CCAACAACTACCTGTTCTGC-3′; R: 5′-GCCTCAAAGATCCCTTCCAG-3′) were used to quantify

EVC-Nluc-CreEGFP or EVC-SIN-Nluc 2 (trans). Standard curves were generated using linear DNA standards of known copy numbers and the results were expressed as RNA copies per milliliter of samples.

### NanoLuc and Firefly luciferase assays

For the analysis of NanoLuc expression in producer cells in Fig. 5*C*, BHK-21 cells were cotransfected with EVP-CP(81-112) and VSV-G expression plasmids, together with either the cis-amplifying EVC-SIN-Nluc construct or the trans-amplifying EVC-SIN-Nluc 2 construct supplemented with EVC-nsP1-4. At 3 days post-transfection, cells were harvested in 100 μL of Passive Lysis Buffer (E1941, Promega). Lysates (20 μL) were assayed in triplicate using the Nano-Glo Luciferase Assay (N1110, Promega) according to the manufacturer’s instructions on a SpectraMax Paradigm multimode microplate reader (Molecular Devices).

For EV-mediated RNA delivery experiments, BHK-21 recipient cells were cultured in 24-well plates (approximately 2.8 × 10 cells per well at the time of EV addition) and received EV-containing supernatants carrying cis-amplifying RNA, trans-amplifying RNA, or conventional nonreplicating mRNA. For experiments in Fig. 6*C*, 100 μL of producer-cell supernatant was added per well. For experiments using concentrated EVs in Fig. 7, 3, 6, 1, and 6 μL of concentrated EV preparations carrying conventional Nluc-CreEGFP mRNA, cis-amplifying RNA, trans-amplifying RNA, and conventional nsP1-4 mRNA, respectively, were added per well. NanoLuc-containing RNA copy numbers were approximately matched between the conventional mRNA and trans-amplifying RNA groups, and the administered RNA copy numbers are shown in Fig. 7*C*. Recipient cells were maintained in 1 mL of DMEM supplemented with 5% FBS and 1% penicillin-streptomycin at 37 °C and 5% CO₂. Cells were harvested at the indicated time points in 100 μL of Passive Lysis Buffer, and NanoLuc activity was measured as described above.

To assess the effects of EV-delivered replicons on plasmid-driven gene expression, BHK-21 recipient cells were transfected with either pEVC-Nluc-CremCherry (200 ng/well, Fig. 4*C*) or TK-Luc2 (100 ng/well, Fig. 6*D*) and simultaneously received 100 μL of EV-containing supernatant. Cells were harvested 2 days later in 100 μL of Passive Lysis Buffer. NanoLuc activity was measured as described above, whereas firefly luciferase activity was measured using the ONE-Glo EX Luciferase Assay Reagent (N1610, Promega). Luciferase activities were normalized to the corresponding mock-treated controls.

### Cell viability assay

BHK-21 recipient cells were treated with concentrated EV preparations as described above. Cellular ATP levels were measured at 2 and 3 days post-EV addition using CellTiter-Glo® Luminescent Cell Viability Assay (G7570, Promega). Luciferase activities were normalized to the mock-treated controls.

### Statistical analysis

Data are presented as mean ± SEM. Statistical analyses were performed using GraphPad Prism, and sample sizes are indicated in the corresponding figures or figure legends. Normality was assessed using the Shapiro-Wilk test, and homogeneity of variances was evaluated using the Brown-Forsythe test. Appropriate parametric or nonparametric statistical tests were selected for one-sample test, two-group comparisons, and one-way analyses based on the distribution of the data and the homogeneity of variances, as described previously (Ma et al 2026). For comparisons involving two independent factors, two-way ANOVA was performed, followed by Tukey’s multiple comparisons test (in Fig. 2*F*). For measurements involving two factors matched by experimental batch, two-way repeated-measures ANOVA with the Geisser-Greenhouse correction was performed, followed by Tukey’s multiple comparisons test (in Fig. 7 *D and E*). Significance thresholds: ns (not significant) p ≥ 0.05, p < 0.05, p < 0.01, p < 0.001.

## Acknowledgments

We thank the DRSC/TRiP Functional Genomics Resources and DRSC-BTRR at Harvard Medical School for access to the SpectraMax Paradigm multi-mode microplate reader.

## Author Contributions

X.M. and C.L.C. designed research; X.M. performed research; X.M. and C.L.C. analyzed data; and X.M. and C.L.C. wrote the paper.

---

**Fig. S1.**
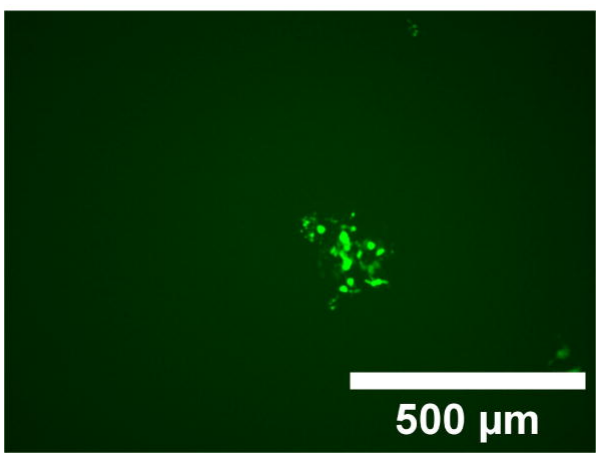
A small cluster and individual EGFP-positive cells in recipient cells of the EVC-SIN-EGFP 4 Group.

**Fig. S2.**
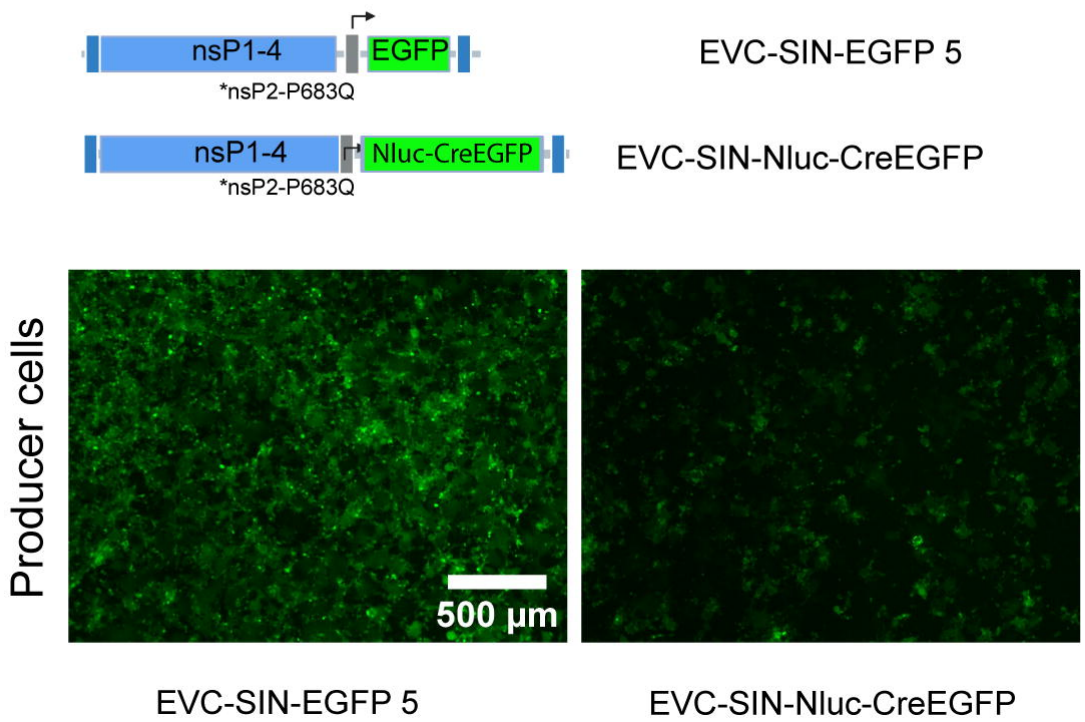
Representative fluorescence images of producer cells at 3 days post-transfection with EVP-CP(81-112), VSV-G, and the indicated EVC construct.

## References

1. Agapov EV, Frolov I, Lindenbach BD, Pragai BM, Schlesinger S, Rice CM. 1998. Noncytopathic Sindbis virus RNA vectors for heterologous gene expression. Proc Natl Acad Sci U S A 95: 12989–94

2. Akhrymuk I, Frolov I, Frolova EI. 2018. Sindbis Virus Infection Causes Cell Death by nsP2-Induced Transcriptional Shutoff or by nsP3-Dependent Translational Shutoff. J Virol 92: e01388–18

3. Akhrymuk I, Kulemzin SV, Frolova EI. 2012. Evasion of the innate immune response: the Old World alphavirus nsP2 protein induces rapid degradation of Rpb1, a catalytic subunit of RNA polymerase II. J Virol 86: 7180–91

4. Beissert T, Perkovic M, Vogel A, Erbar S, Walzer KC, et al. 2020. A Trans-amplifying RNA Vaccine Strategy for Induction of Potent Protective Immunity. Mol Ther 28: 119–28

5. Blakney AK, McKay PF, Shattock RJ. 2018. Structural Components for Amplification of Positive and Negative Strand VEEV Splitzicons. Front Mol Biosci 5: 71

6. Bloom K, van den Berg F, Arbuthnot P. 2021. Self-amplifying RNA vaccines for infectious diseases. Gene Ther 28: 117–29

7. Boghici DT, Yong D, Vidal SM, Liu G. 2026. Alphavirus replicase and regulatory RNA elements in host interactions and viral vector engineering. J Virol 100: e0177825

8. Bredenbeek PJ, Frolov I, Rice CM, Schlesinger S. 1993. Sindbis virus expression vectors: packaging of RNA replicons by using defective helper RNAs. J Virol 67: 6439–46

9. Casmil IC, Jin J, Won EJ, Huang C, Liao S, et al. 2025. The advent of clinical self-amplifying RNA vaccines. Mol Ther 33: 2565–82

10. Chen X, Sun YC, Zhan H, Kebschull JM, Fischer S, et al. 2019. High-Throughput Mapping of Long-Range Neuronal Projection Using In Situ Sequencing. Cell 179: 772–86 e19

11. Diatta A, Piver E, Collin C, Vaudin P, Pages JC. 2005. Semliki Forest virus-derived virus-like particles: characterization of their production and transduction pathways. J Gen Virol 86: 3129–36

12. Dominguez F, Palchevska O, Frolova EI, Frolov I. 2023. Alphavirus-based replicons demonstrate different interactions with host cells and can be optimized to increase protein expression. J Virol 97: e0122523

13. Dryga SA, Dryga OA, Schlesinger S. 1997. Identification of mutations in a Sindbis virus variant able to establish persistent infection in BHK cells: the importance of a mutation in the nsP2 gene. Virology 228: 74–83

14. Dubensky TW, Jr., Driver DA, Polo JM, Belli BA, Latham EM, et al. 1996. Sindbis virus DNA-based expression vectors: utility for in vitro and in vivo gene transfer. J Virol 70: 508–19

15. Fedor MJ, Uhlenbeck OC. 1992. Kinetics of intermolecular cleavage by hammerhead ribozymes. Biochemistry 31: 12042–54

16. Frolov I, Agapov E, Hoffman TA, Jr., Pragai BM, Lippa M, et al. 1999. Selection of RNA replicons capable of persistent noncytopathic replication in mammalian cells. J Virol 73: 3854–65

17. Frolov I, Frolova E, Schlesinger S. 1997. Sindbis virus replicons and Sindbis virus: assembly of chimeras and of particles deficient in virus RNA. J Virol 71: 2819–29

18. Frolov I, Garmashova N, Atasheva S, Frolova EI. 2009. Random insertion mutagenesis of sindbis virus nonstructural protein 2 and selection of variants incapable of downregulating cellular transcription. J Virol 83: 9031–44

19. Frolov I, Hoffman TA, Pragai BM, Dryga SA, Huang HV, et al. 1996. Alphavirus-based expression vectors: strategies and applications. Proc Natl Acad Sci U S A 93: 11371–7

20. Frolova EI, Gorchakov R, Pereboeva L, Atasheva S, Frolov I. 2010. Functional Sindbis virus replicative complexes are formed at the plasma membrane. J Virol 84: 11679–95

21. Garmashova N, Gorchakov R, Frolova E, Frolov I. 2006. Sindbis virus nonstructural protein nsP2 is cytotoxic and inhibits cellular transcription. J Virol 80: 5686–96

22. Garmashova N, Gorchakov R, Volkova E, Paessler S, Frolova E, Frolov I. 2007. The Old World and New World alphaviruses use different virus-specific proteins for induction of transcriptional shutoff. J Virol 81: 2472–84

23. Geall AJ, Verma A, Otten GR, Shaw CA, Hekele A, et al. 2012. Nonviral delivery of self-amplifying RNA vaccines. Proc Natl Acad Sci U S A 109: 14604–9

24. Ghanem A, Kern A, Conzelmann KK. 2012. Significantly improved rescue of rabies virus from cDNA plasmids. Eur J Cell Biol 91: 10–6

25. Gorchakov R, Frolova E, Williams BR, Rice CM, Frolov I. 2004. PKR-dependent and - independent mechanisms are involved in translational shutoff during Sindbis virus infection. J Virol 78: 8455–67

26. Grakoui A, Levis R, Raju R, Huang HV, Rice CM. 1989. A cis-acting mutation in the Sindbis virus junction region which affects subgenomic RNA synthesis. J Virol 63: 5216–27

27. Hajjou M, Hill KR, Subramaniam SV, Hu JY, Raju R. 1996. Nonhomologous RNA-RNA recombination events at the 3’ nontranslated region of the Sindbis virus genome: hot spots and utilization of nonviral sequences. J Virol 70: 5153–64

28. Herweijer H, Latendresse JS, Williams P, Zhang G, Danko I, et al. 1995. A plasmid-based self-amplifying Sindbis virus vector. Hum Gene Ther 6: 1161–7

29. Hick TAH, Geertsema C, Nguyen W, Bishop CR, van Oosten L, et al. 2024a. Safety concern of recombination between self-amplifying mRNA vaccines and viruses is mitigated in vivo. Mol Ther 32: 2519–34

30. Hick TAH, Geertsema C, Nijland R, Pijlman GP. 2024b. Packaging of alphavirus-based self-amplifying mRNA yields replication-competent virus through a mechanism of aberrant homologous RNA recombination. mBio 15: e0249424

31. Hill KR, Hajjou M, Hu JY, Raju R. 1997. RNA-RNA recombination in Sindbis virus: roles of the 3’ conserved motif, poly(A) tail, and nonviral sequences of template RNAs in polymerase recognition and template switching. J Virol 71: 2693–704

32. Hubby B, Talarico T, Maughan M, Reap EA, Berglund P, et al. 2007. Development and preclinical evaluation of an alphavirus replicon vaccine for influenza. Vaccine 25: 8180–9

33. Hyvarinen A, Yongabi F, Makinen K, Wahlfors J, Pellinen R. 2013. Recombination of replicon and helper RNAs and the emergence of propagation-competent vectors upon Sindbis virus vector production. Int J Mol Med 32: 410–22

34. Kamrud KI, Alterson K, Custer M, Dudek J, Goodman C, et al. 2010. Development and characterization of promoterless helper RNAs for the production of alphavirus replicon particle. J Gen Virol 91: 1723–7

35. Karki D, LaPointe AT, Isom C, Thomas M, Sokoloski KJ. 2025. Mechanistic insights into Sindbis virus infection: noncapped genomic RNAs enhance the translation of capped genomic RNAs to promote viral infectivity. Nucleic Acids Res 53: gkae1230

36. Kebschull JM, Garcia da Silva P, Reid AP, Peikon ID, Albeanu DF, Zador AM. 2016a. High-Throughput Mapping of Single-Neuron Projections by Sequencing of Barcoded RNA. Neuron 91: 975–87

37. Kebschull JM, Garcia da Silva P, Zador AM. 2016b. A New Defective Helper RNA to Produce Recombinant Sindbis Virus that Infects Neurons but does not Propagate. Front Neuroanat 10: 56

38. Kuhn RJ, Griffin DE, Owen KE, Niesters HG, Strauss JH. 1996. Chimeric Sindbis-Ross River viruses to study interactions between alphavirus nonstructural and structural regions. J Virol 70: 7900–9

39. Legault P, Li J, Mogridge J, Kay LE, Greenblatt J. 1998. NMR structure of the bacteriophage lambda N peptide/boxB RNA complex: recognition of a GNRA fold by an arginine-rich motif. Cell 93: 289–99

40. Liljestrom P, Garoff H. 1991. A new generation of animal cell expression vectors based on the Semliki Forest virus replicon. Biotechnology (N Y) 9: 1356–61

41. Linger BR, Kunovska L, Kuhn RJ, Golden BL. 2004. Sindbis virus nucleocapsid assembly: RNA folding promotes capsid protein dimerization. RNA 10: 128–38

42. Ljungberg K, Liljestrom P. 2015. Self-replicating alphavirus RNA vaccines. Expert Rev Vaccines 14: 177–94

43. Lundstrom K. 2021. Self-Replicating RNA Viruses for Vaccine Development against Infectious Diseases and Cancer. Vaccines (Basel) 9: 1187

44. Ly HH, Daniel S, Soriano SKV, Kis Z, Blakney AK. 2022. Optimization of Lipid Nanoparticles for saRNA Expression and Cellular Activation Using a Design-of-Experiment Approach. Mol Pharm 19: 1892–905

45. Ma L, Lin Y. 2025. Orthogonal RNA replication enables directed evolution and Darwinian adaptation in mammalian cells. Nat Chem Biol 21: 451–63

46. Ma X, Zhao SR, Cepko CL. 2026. Humanized extracellular vesicles for efficient RNA delivery. Proc Natl Acad Sci U S A 123: e2525726123

47. Mc Cafferty S, De Temmerman J, Kitada T, Becraft JR, Weiss R, et al. 2021. In Vivo Validation of a Reversible Small Molecule-Based Switch for Synthetic Self-Amplifying mRNA Regulation. Mol Ther 29: 1164–73

48. McGee JE, Kirsch JR, Kenney D, Cerbo F, Chavez EC, et al. 2025. Complete substitution with modified nucleotides in self-amplifying RNA suppresses the interferon response and increases potency. Nat Biotechnol 43: 720–26

49. Oda Y, Kumagai Y, Kanai M, Iwama Y, Okura I, et al. 2024. Immunogenicity and safety of a booster dose of a self-amplifying RNA COVID-19 vaccine (ARCT-154) versus BNT162b2 mRNA COVID-19 vaccine: a double-blind, multicentre, randomised, controlled, phase 3, non-inferiority trial. Lancet Infect Dis 24: 351–60

50. Perkovic M, Gawletta S, Hempel T, Brill S, Nett E, et al. 2023. A trans-amplifying RNA simplified to essential elements is highly replicative and robustly immunogenic in mice. Mol Ther 31: 1636–46

51. Perri S, Driver DA, Gardner JP, Sherrill S, Belli BA, et al. 2000. Replicon vectors derived from Sindbis virus and Semliki forest virus that establish persistent replication in host cells. J Virol 74: 9802–7

52. Perri S, Greer CE, Thudium K, Doe B, Legg H, et al. 2003. An alphavirus replicon particle chimera derived from venezuelan equine encephalitis and sindbis viruses is a potent gene-based vaccine delivery vector. J Virol 77: 10394–403

53. Pietila MK, van Hemert MJ, Ahola T. 2018. Purification of Highly Active Alphavirus Replication Complexes Demonstrates Altered Fractionation of Multiple Cellular Membranes. J Virol 92: e01852–17

54. Polo JM, Belli BA, Driver DA, Frolov I, Sherrill S, et al. 1999. Stable alphavirus packaging cell lines for Sindbis virus and Semliki Forest virus-derived vectors. Proc Natl Acad Sci U S A 96: 4598–603

55. Popova PG, Lagace MA, Tang G, Blakney AK. 2024. Effect of in vitro transcription conditions on yield of high quality messenger and self-amplifying RNA. Eur J Pharm Biopharm 198: 114247

56. Pushko P, Parker M, Ludwig GV, Davis NL, Johnston RE, Smith JF. 1997. Replicon-helper systems from attenuated Venezuelan equine encephalitis virus: expression of heterologous genes in vitro and immunization against heterologous pathogens in vivo. Virology 239: 389–401

57. Raju R, Subramaniam SV, Hajjou M. 1995. Genesis of Sindbis virus by in vivo recombination of nonreplicative RNA precursors. J Virol 69: 7391–401

58. Reed DS, Glass PJ, Bakken RR, Barth JF, Lind CM, et al. 2014. Combined alphavirus replicon particle vaccine induces durable and cross-protective immune responses against equine encephalitis viruses. J Virol 88: 12077–86

59. Rice CM, Levis R, Strauss JH, Huang HV. 1987. Production of infectious RNA transcripts from Sindbis virus cDNA clones: mapping of lethal mutations, rescue of a temperature-sensitive marker, and in vitro mutagenesis to generate defined mutants. J Virol 61: 3809–19

60. Rolls MM, Haglund K, Rose JK. 1996. Expression of additional genes in a vector derived from a minimal RNA virus. Virology 218: 406–11

61. Rolls MM, Webster P, Balba NH, Rose JK. 1994. Novel infectious particles generated by expression of the vesicular stomatitis virus glycoprotein from a self-replicating RNA. Cell 79: 497–506

62. Rose NF, Buonocore L, Schell JB, Chattopadhyay A, Bahl K, et al. 2014. In vitro evolution of high-titer, virus-like vesicles containing a single structural protein. Proc Natl Acad Sci U S A 111: 16866–71

63. Rupp JC, Sokoloski KJ, Gebhart NN, Hardy RW. 2015. Alphavirus RNA synthesis and non-structural protein functions. J Gen Virol 96: 2483–500

64. Schmidt C, Hastert FD, Gerbeth J, Beissert T, Sahin U, et al. 2022. A Bivalent Trans-Amplifying RNA Vaccine Candidate Induces Potent Chikungunya and Ross River Virus Specific Immune Responses. Vaccines (Basel) 10: 1374

65. Smerdou C, Liljestrom P. 1999. Two-helper RNA system for production of recombinant Semliki forest virus particles. J Virol 73: 1092–8

66. Sokoloski KJ, Haist KC, Morrison TE, Mukhopadhyay S, Hardy RW. 2015. Noncapped Alphavirus Genomic RNAs and Their Role during Infection. J Virol 89: 6080–92

67. Sokoloski KJ, Nease LM, May NA, Gebhart NN, Jones CE, et al. 2017. Identification of Interactions between Sindbis Virus Capsid Protein and Cytoplasmic vRNA as Novel Virulence Determinants. PLoS Pathog 13: e1006473

68. Spuul P, Balistreri G, Hellstrom K, Golubtsov AV, Jokitalo E, Ahola T. 2011. Assembly of alphavirus replication complexes from RNA and protein components in a novel trans-replication system in mammalian cells. J Virol 85: 4739–51

69. Strauss JH, Strauss EG. 1994. The alphaviruses: gene expression, replication, and evolution. Microbiol Rev 58: 491–562

70. Tan R, Frankel AD. 1995. Structural variety of arginine-rich RNA-binding peptides. Proc Natl Acad Sci U S A 92: 5282–6

71. Vallet T, Vignuzzi M. 2025. Self-Amplifying RNA: Advantages and Challenges of a Versatile Platform for Vaccine Development. Viruses 17: 566

72. Vogel AB, Lambert L, Kinnear E, Busse D, Erbar S, et al. 2018. Self-Amplifying RNA Vaccines Give Equivalent Protection against Influenza to mRNA Vaccines but at Much Lower Doses. Mol Ther 26: 446–55

73. Warrier R, Linger BR, Golden BL, Kuhn RJ. 2008. Role of sindbis virus capsid protein region II in nucleocapsid core assembly and encapsidation of genomic RNA. J Virol 82: 4461–70

74. Wayne CJ, Blakney AK. 2024. Self-amplifying RNA COVID-19 vaccine. Cell 187: 1822–22 e1

75. Weiss BG, Schlesinger S. 1991. Recombination between Sindbis virus RNAs. J Virol 65: 4017–25

76. Yamanaka R, Xanthopoulos KG. 2004. Development of improved Sindbis virus-based DNA expression vector. DNA Cell Biol 23: 75–80

77. Yildiz A, Hasani A, Hempel T, Kohl N, Beicht A, et al. 2024a. Trans-amplifying RNA expressing functional miRNA mediates target gene suppression and simultaneous transgene expression. Mol Ther Nucleic Acids 35: 102162

78. Yildiz A, Raileanu C, Beissert T. 2024b. Trans-Amplifying RNA: A Journey from Alphavirus Research to Future Vaccines. Viruses 16: 503

79. Zhang K, Tao H, Zhu D, Yue Z, Hu S, et al. 2026. Single intramuscular injection of self-amplifying RNA of Nppa to treat myocardial infarction. Science 391: edau9394

80. Zimmermann L, Erbar S. 2024. Trans-Amplifying RNA Vaccines Against Infectious Diseases: A Comparison with Non-Replicating and Self-Amplifying RNA. Methods Mol Biol 2786: 135–44

81. Zong Y, Jin C, Cheng Q. 2026. Self-Amplifying RNA-Based Therapeutics: Advances, Challenges, and Future Perspectives. Small 22: e75396

